# Curvature regulation in vertex model reveals active fluid phase with long-range multicellular structures

**DOI:** 10.64898/2026.12.04.771357

**Authors:** Mohammad Salar Ghasemi Nasab, Szymon Starzonek, Anna Kicheva, Marcin Zagorski

## Abstract

Vertex models link epithelial cell shape to tissue mechanics, but typically treat tricellular junctions as points without an energetic preference for local geometry. Here we show that while the standard area-perimeter models capture tissue jamming, they cannot simultaneously reproduce cell elongation and the low fraction of sharp junctional angles observed in segmented epithelia from fruit fly, quail, zebrafish and mouse. Motivated by the mechanical stiffness of tricellular junctions, we introduce a local curvature energy term at cellular vertices that regulates junctional angles while preserving overall cell anisotropy and improving the agreement with segmented datasets. Furthermore, curvature regulation introduces geometric frustration that prevents the glassy arrest observed in low noise regimes of classic models and instead promotes cellular rearrangements. An active fluid state is thus maintained without fluctuations in the internal line tension. Globally, this frustration promotes nematic ordering and leads to the emergence of tortuous chains of elongated cells. Together, our findings identify local junctional geometry as a control parameter linking cellular morphology, tissue dynamics, and emergent multicellular organization.

## INTRODUCTION

Epithelial tissues exhibit collective mechanical behavior arising from the interplay between cell geometry and mechanics, including cortical tension, cell-cell adhesion, and active motility [1, 2]. Vertex models provide a minimal description of such tissues by representing each cell as a polygon whose vertices move in response to mechanical forces [3–6]. In their standard form, these models assign an energy cost to deviations of each cell from a preferred area and perimeter. These two geometric constraints are sufficient to capture many aspects of tissue rigidity, fluidization, and jamming [7, 8].

However, the standard area-perimeter formulation does not take into account the mechanical stiffness of tricellular junctions. As a result, two cells with similar area and perimeter can have substantially different interior angles between adjacent edges (hereafter referred to as “junctional angles”) while carrying nearly identical mechanical energy. Several studies have indicated the importance of the in-plane curvature of cell boundaries for the mechanical properties of epithelial tissues [9–13]. Recently, the boundary curvature was effectively approximated through Young-Laplace law as the difference between the pressures of neighboring cells divided by the interfacial tension between these cells [9]. One of the key findings of [9] was that curved edges fluidize tissues at lower values of the cell shape index than in standard models, indicating that curvature can substantially affect tissue dynamics. Curved cell edges were also shown to be important for cell invasion and engulfment [13]. In most scenarios, including curved edges allowed cells to undergo deformation more easily, affecting both tissue morphology and dynamics.

Here, we argue that the local curvature at tricellular junctions constrains junctional angles in a way that standard vertex models do not capture, by providing cells with local stiffness to resist bending at vertices. Epithelial junction organization depends on the rigidity of the actomyosin cortex [14], the anchoring of actin filaments at the tricellular junctions [15–17], apical microtubule networks [18], and microtubule marginal bands formed inside the apical surface [19]. Furthermore, E-cadherin-mediated adhesion restricts tricellular vertex motion through increased local friction and effective junctional stiffness [20]. In frog embryos, the mechanosensitive protein vinculin is recruited to the tricellular junctions in response to increased mechanical tension, where it helps anchor the actomyosin network [17]. Thus, not only the shape of edges but also the stiffness of regions close to the tricellular junctions could contribute to the mechanical response of epithelial tissues.

Another, more pragmatic, motivation came from available experimental datasets with segmented tissues for a range of model organisms, including the fruit fly pupal wing epithelium [21, 22], the EpiCure collection [23, 24] and the neuroepithelium of the mouse spinal cord [25], for which we could not simultaneously match both normalized perimeter (effective shape index) and the fraction of cells whose smallest junctional angle is less than 90^*°*^(defined as sharp cells). The classic vertex model with area and perimeter terms could reproduce the more elongated shape of cells to some extent, yet the cells maintained sharp junctional angles and the fraction of such cells was consistently higher than in the segmented tissues. Adding noise to the internal line tension only partly mitigated this discrepancy by regularizing some of the cell tricellular junctions to have similar junctional angles. Taken together, this indicated that although in segmented tissues the overall cell shape index can be reproduced, the classic vertex model overestimates the fraction of cells with sharp junctional angles characteristic of developing tissues.

By introducing a curvature-constraining term to the classic vertex model, we investigate how both the level of curvature and curvature stiffness affect the morphology and dynamics of simulated tissues. We found that, fixing the curvature at high levels of rigidity still allows for fluid-like behavior in the regions with a preference for elongated cells even without active fluctuations of the internal line tension. This is contrast to the classic vertex model, where this region has a degenerate ground state that resembles a glass or a frozen liquid [6, 26, 27]. Constraining the local curvature introduces geometric frustration, as the junctional angles at tricellular junction add up to 360^*°*^ only for hexagonal curvature. However, geometrical frustration by itself would only result in jamming of the tissue in a fixed configuration. By allowing for cellular rearrangements through T1 transitions, the tissue with curvature is actively driven through a rugged energy landscape that provides an example of a non-equilibrium steady state.

To understand how local geometric constraints affect tissue dynamics, we use concepts from glass physics that distinguish the timescale of relaxation from its collective character. This allows us to examine how curvature regulation influences both the rate and the fluctuations of tissue relaxation, while comparison with local nematic order and multicellular organization provides a basis for exploring the relationship between structure and dynamics.

Globally, in a confluent tissue, a single cell cannot independently minimize its bending energy due to the pressure and geometrical constraints imposed by its neighbors. For elongated cells, this is achieved by cell-cell alignment, resulting in one-dimensional structures resembling stress dissipation pathways characteristic of glassy fluids [7, 11, 28–33]. Here we show that, these chain-like assemblies of co-aligned cells correspond to local nematic domains. Driven by curvature-induced geometric frustration, these structures exhibit different levels of tortuosity, resulting in a mixture of differently oriented bent chains on a global scale. Importantly, these structures are neither static nor frozen in time; they are transient cooperative clusters of cells. The active nature of these dynamics results from the competition of area, perimeter and curvature energy terms that for a fixed tissue size cannot be (in general) minimized at the same time. Taken together, local curvature-induced ordering, through mesoscopic cellular alignments, results in the emergence of long-range multicellular structures.

## RESULTS

### Curvature regulation reconciles cell elongation with junctional angles

To control the degree of freedom of edge-to-edge angles and the stiffness of tricellular junctions, we introduced a curvature-constraining term to the classic vertex model. For each cell, we estimate the local curvature at each of the cell’s vertices by fitting an arc through it and its two neighboring vertices, and taking the curvature as the inverse of the radius of this arc, Fig. 1a. The area of the triangle formed by these three vertices is computed and used as a weighting factor. We predicted that for lower imposed curvature there would be fewer cells with sharp angles, whereas for higher curvatures these cells would be overrepresented with respect to no-curvature scenario. Our simulations show this behavior, as reflected in the fraction of sharp cells (cells with at least one junctional angle *<* 90^*°*^) across different values of preferred normalized perimeter *p*_0_ and noise in the internal line tension *σ*. The measured fraction of sharp cells showed a strong dependence on these parameters, Fig. 1b,c and Fig. S1a. Without curvature, we found that for low *p*_0_ the simulated tissue exhibited hexagonal-grid structure with no sharp cells, Fig. S1 b, whereas increasing *p*_0_ drove the fraction of sharp cells to over 60% at *p*_0_ = 3.9 and low noise, Fig. S1 c, a trend that held as noise increased, Fig. S1d. However, constraining cells toward hexagonal 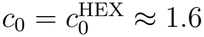 or half-hexagonal curvature, 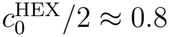, resulted in significant reduction of sharp cells to about 10% at high *p*_0_, Fig. 1d. In contrast, constraining curvature to one-and-a-half hexagonal curvature, 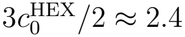, resulted in about 70% of sharp cells, Fig. 1d. Interestingly, irrespective of the imposed curvature, as noise in the internal line tension is increased, the fraction of sharp cells is elevated, Fig. S1e. For instance, for the 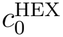 curvature, at high noise and high *p*_0_, the fraction of sharp cells gets to the levels of around 60% characteristic of the case without curvature, and for the 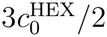 curvature this fraction is over 80%. Taken together, these results indicate that local curvature regulation strongly influences the fraction of cells with sharp angles, while line-tension noise modulates this effect.

**FIG. 1.**
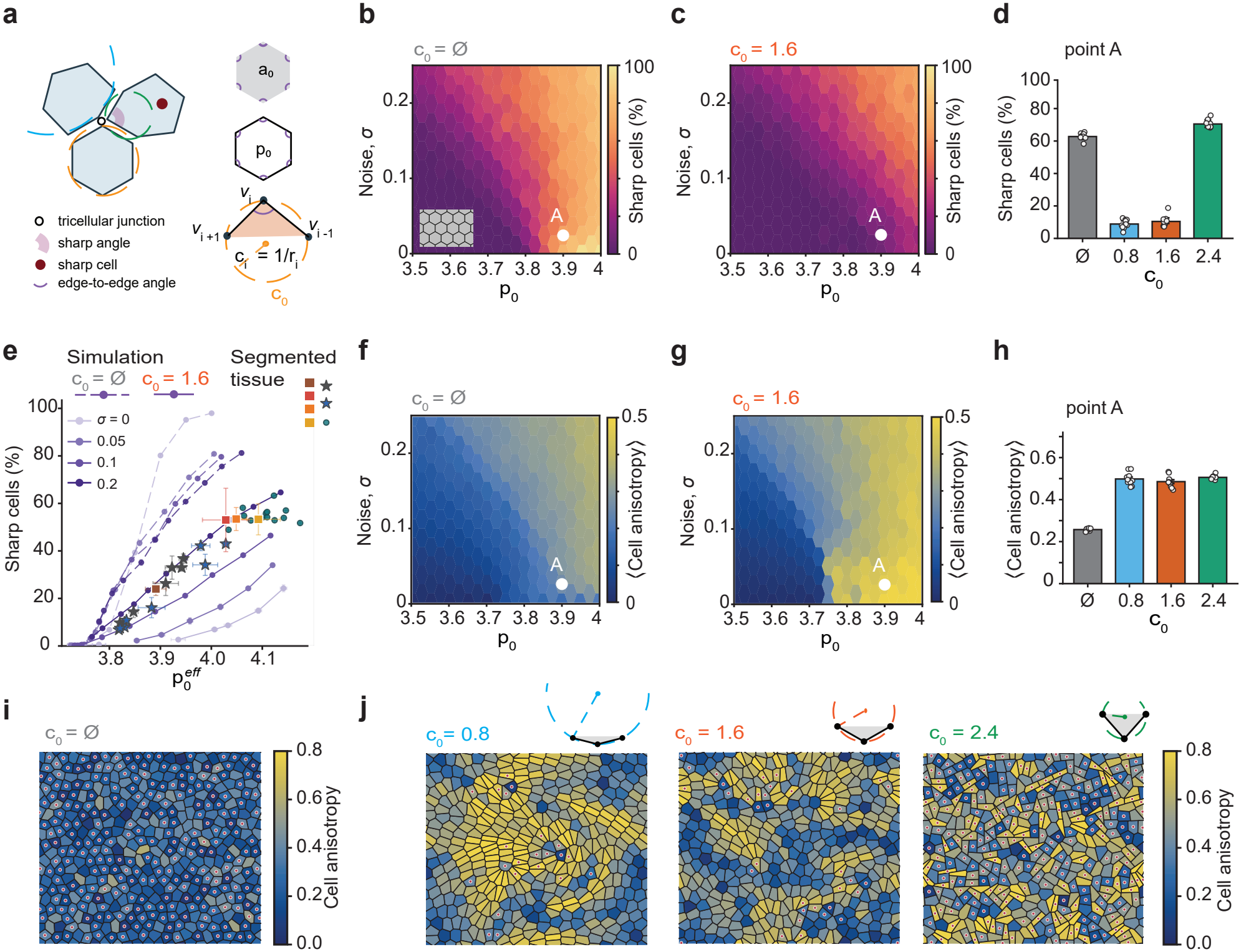
Local curvature regulation controls sharp junctional angles and cell anisotropy in epithelial tissues. **a**, Schematic of three cells at a tricellular junction, illustrating local curvature and junctional angles. A sharp cell has at least one angle below 90^*°*^ (red dot). Preferred curvatures are 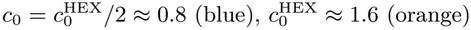, and 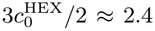 (green), with colors preserved throughout the figures. **b**,**c**, Fraction of sharp cells in the (*p*_0_, *σ*) phase diagram without curvature regulation (*c*_0_ = ∅, b) and with 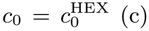. **d**, Percentage of sharp cells for no-curvature and with different preferred curvatures at point A (*p*_0_ = 3.9, *σ* = 0.025). Holm-adjusted *p*-values relative to *c*_0_ = ∅ are 5.6 *×* 10^−19^, 2.3 *×* 10^−16^, and 3.7 *×* 10^−7^ for 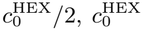, and 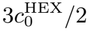, respectively. **e**, Fraction of sharp cells versus effective shape index 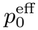 for 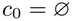 (dashed lines) and 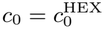 (solid lines) at different noise levels. Experimental segmented tissues include *Drosophila* pupal wings (wild type 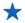, Dumpy mutant 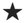), quail gastrulating tissue (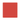), *Drosophila* abdominal epithelium (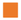), zebrafish telencephalon (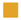), *Drosophila* notum (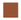), and mouse neural tube at E11.5 (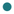) [21–25]. Wing data were averaged over 30-frame groups, EpiCure data over each movie, and neural tube data were not averaged across tissue regions. **f**,**g**, Mean cell anisotropy in the (*p*_0_, *σ*) phase diagram for (*c*_0_ = ∅,f) and 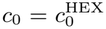 (g). **h**, Mean cell anisotropy at point A for *c*_0_ = ∅ and different preferred curvatures. Holm-adjusted *p*-values relative to *c*_0_ = ∅ are 7.3 *×* 10^−10^, 7.3 *×* 10^−10^, and 1.9 *×* 10^−20^ for 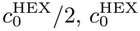, and 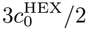, respectively. **i**,**j**, Representative tissue snapshots at point A without curvature regulation (i) and with different preferred curvatures (j). Cells are colored by anisotropy, and sharp cells are marked with red dots. All simulation measurements were obtained at the end of simulations. In **d**,**h**, bars represent mean *±* SEM, with individual simulation values shown as circles. Statistical significance was assessed using two-sided Welch’s *t*-tests with Holm–Bonferroni correction for multiple comparisons (*n* = 10 independent simulations per condition).

To test how these predictions compare with biological systems, we analyzed available experimental datasets of segmented tissues across several model organisms, including the fruit fly pupal wing epithelium [21, 22], the EpiCure collection [23, 24], and the neuroepithelium of the mouse spinal cord [25]. In these segmented tissues, the classic vertex model with only area and perimeter terms could not simultaneously match both the measured normalized perimeter (effective shape index, 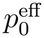) and the fraction of sharp cells. Specifically, the classic vertex model could reproduce 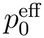over the considered range from 3.7 to 4.0, yet the simulated cells maintained sharp junctional angles, yielding a fraction of sharp cells consistently higher than that observed in the experimental data, Fig. 1e. Adding noise to the internal line tension only partly mitigated this discrepancy by extending the range of effective shape index, as well as regularizing some of the tricellular junctions toward more uniform junctional angles, whether evaluated as a function of 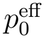or as a function of cell anisotropy, Fig. S1f. By contrast, imposing 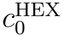 resulted in simulated tissues that reproduced both the effective shape index and the lower fraction of sharp cells seen in the segmented tissues. Imposing a lower preferred curvature 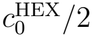 further decreased the fraction of sharp cells, whereas increasing curvature 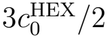 although increased the fraction of sharp cells it additionally resulted in cells that were more elongated than in the segmented tissues, Fig. S1g.

Motivated by the interplay between cell elongation and junctional geometry observed in the experimental data, we next quantified cell anisotropy in our simulations to further understand what types of cellular shapes are preferred under imposed target curvature, varied preferred normalized perimeter, and noise. Here, regular hexagonal cells have cell anisotropy *s* = 0 and extremely elongated cells have *s* = 1, see Methods: Data Analysis. We reasoned that as cell anisotropy is increased, their junctional angles may remain unchanged, resulting in a decoupling of anisotropy from the fraction of sharp cells. In the case of no curvature, the cell anisotropy was mostly coupled with the fraction of sharp cells, with the notable exception of small region with very high *p*_0_ and low noise in which cells had low anisotropy and sharp angles, compare Fig. 1b and Fig. 1f. However, when cells were constrained with hexagonal curvature, the mean anisotropy decoupled from the fraction of sharp cells already for *p*_0_ *>* 3.75, exhibiting a sharp increase to a plateau of *s ≈* 0.5, Fig. 1g. We observed a similar effect of sharp increase of cell anisotropy for both 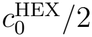 and 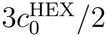 curvatures, Fig. 1h and Fig. S2a,b. Higher noise in the internal line tension decreased the differences of cell anisotropy for cells that were already elongated *p*_0_ *>* 3.75, across the considered curvatures, Fig. S2c. Nevertheless, for cells that were initially hexagonal-like, *p*_0_ *<* 3.75, upon increasing noise, the cell anisotropy increased as well. This effect was most pronounced for 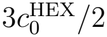 curvature, as cell anisotropy exhibited a sharp rise from *s* = 0 to *s ≈* 0.4 upon increasing noise to moderate levels (*σ >* 0.1), indicating that large curvature can affect anisotropy also for tissues with a regular hexagonal structure, Fig. S2d. Overall, this indicates that constraining both target perimeter and target curvature results in decoupling of cell anisotropy from junctional angles, allowing for highly anisotropic cells without sharp angles.

The presence of highly anisotropic cells that have different fractions of sharp junctional angles depending on curvature, suggests that cell shape can exhibit different levels of heterogeneity. To test this, we investigated the distribution of cell anisotropy, for no-curvature and with curvature varied from 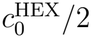 to 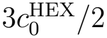 at selected points in (*p*_0_, *σ*) space. Strikingly, the cell anisotropy for any considered curvature ranged from 0 to about 0.9 and even higher values for 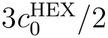 curvature, Fig. S2e (at point A, as in Fig. 1f). In addition, the distributions were skewed towards higher anisotropy. In contrast, without curvature, the cell anisotropy was between 0 and 0.6 for the same *p*_0_ and *σ*, and the distribution was roughly symmetric, Fig. S2e. The spatial arrangement of cells in the tissue, supported this observation, as the simulated tissue without curvature was to a large extent homogeneous, whereas tissues with imposed curvatures, were heterogeneous mixtures of roundish and highly elongated cells, Fig. 1i,j. As noise increased, the differences between tissues with and without curvature were less pronounced. The heterogeneity in cell anisotropy was mostly accompanied by heterogeneity in cell size, ranging to CV of area *≈* 10% for half- and hexagonal curvature, and *≈* 17% for one-and-a-half hexagonal curvature, Fig. S3a. Hence, we concluded that the change in cell shape heterogeneity together with the sharp increase in cell anisotropy for low levels of noise, suggests that we have a new morphological phase distinct from the expected shape-homogenous phase of the classic vertex model, Fig. 1h.

### Single-cell geometry explains curvature-dependent cell shapes

To further investigate how curvature drives cell anisotropy to higher values, we asked what the preferred target shape index *p*_0_ is for a given imposed curvature *c*_0_. We reasoned that, as imposed *p*_0_ is increased the measured effective shape index 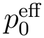 should also increase, potentially indicating more elongated and hence more anisotropic cells. Indeed, for simulations without curvature and no noise, the agreement between *p*_0_ and 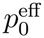was perfect, Fig. S3b. However, as curvature was imposed the 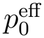increased sharply, irrespective of noise, Fig. S3c. Motivated by this observation, we considered a toy model of a single cell with two symmetry axes, and were able to derive an exact relation between *p*_0_ and *c*_0_ for a cell shape that minimizes all terms in eq. (2) for *c*_0_ lower than or equal to 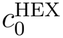 curvature, see Supplementary Section I.

In short, we solved the energy minimization problem by first considering the regular hexagon of unit area inscribed in the circle of radius 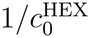, and 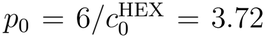, as all energy terms in eq. (2) vanish for such a hexagon, and then gradually increased the radius of the circle circumscribed about the hexagon. As a result the curvature decreased, and the hexagon was stretched. Already, for doubling of the radius, so *c*_0_ = 0.806, the estimated *p*_0_ = 5.71, and extremely high cell anisotropy of *s* = 0.95. For a general polygonal shape with unit area we show that asymptotically as *c*_0_ goes to 0, the *p*_0_ scales as 4*/c*_0_, which is a simple consequence of maintaining shape with unit area inside infinitely enlarged circle.

When increasing *c*_0_ above hexagonal curvature, a different strategy of energy optimization is needed as the regular hexagonal cell of unit area cannot be compressed by decreasing the circle radius and still maintains its unit area. There locally for a subset of cell vertices the curvature can be increased, but other vertices minimize the curvature term by minimizing the triangle area 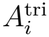. As an analytical proof of concept, we show that if the unit hexagon is transformed into an equilateral triangle, by pulling inward every other vertex, and enlarging such a triangle to unit area, such a shape has *c*_0_ = 2.28 and *p*_0_ = 4.56 (the three midpoint vertices are collinear with their neighbors, 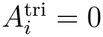, and thus do not contribute to the curvature energy). Hence, for 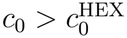 we expect that cell shapes will be more elongated with a mixture of sharp and straight angles between the edges. This prediction is in good agreement with the simulated tissue for 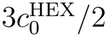 curvature, that exhibits straight angles, or equivalently two collinear edges, Fig. 1h. Altogether, the analytical model predictions jointly with quantified geometrical properties of cells, indicate thatcurvature provides a knob that controls the local angles between edges. As we investigate further this has profound consequences for both the dynamics and local alignment of cells, see Video S1.

### Curvature turns glassy state into structured active fluid

To investigate the impact of curvature regulation on the tissue dynamics we quantified the self-overlap *F*_*s*_ [7, 25, 31–33] across the (*p*_0_, *σ*) space for the no-curvature, *K*_*C*_ = 0, and then in 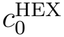 curvature scenario. In the case without curvature the *F*_*s*_ exhibited a very sharp transition between solid-like region with all cells remaining close to their initial positions and a fluid-like region where most of the cells moved beyond the characteristic displacement threshold, Fig. 2a. If we overlay the transition contour of 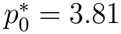 on the (*p*_0_, *σ*) space, as an indicator of solid to fluid-like transition we see mostly good agreement [7, 26]. The discrepancy between 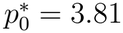 and the self-overlap indicated phase appears in the region with very low noise (*σ <* 0.07) and high *p*_0_ in which cells exhibit substantial slowdown. In practice, running 10 times longer simulation in this region, results in 25.6% of cells leave their initial positions compared with the 1.8% of cells for the default number of simulation steps, Fig. S4a. This region corresponds to the glassy (or “frozen”) phase with an extremely long relaxation time reported in [7, 34]. With the 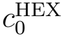 curvature imposed, the (*p*_0_, *σ*) space is again subdivided into solid-like and fluid-like regions. However, in contrast with the no-curvature case, the transition contour of 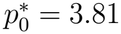 overlaid on the (*p*_0_, *σ*) space, exhibits perfect agreement with the line of solid-to-fluid like transition as indicated by self-overlap, Fig. 2b. Specifically, almost all cells leave their initial position also deep inside the previously glassy region of the (*p*_0_, *σ*) space, Fig. 2b. We further corroborated this observation, by quantifying mean squared displacement (MSD) and corresponding effective diffusion coefficient *D*_eff_ as proxies for cell spreading, Fig. S5a,b,c. The *D*_eff_ for 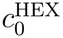 exhibited a sharp increase around *p*_0_ = 3.75, and then it only weakly increased for even higher values of *p*_0_. Taken together, imposing curvature fluidizes tissue in a region that without curvature would exhibit long relaxation times and glassy dynamics.

**FIG. 2.**
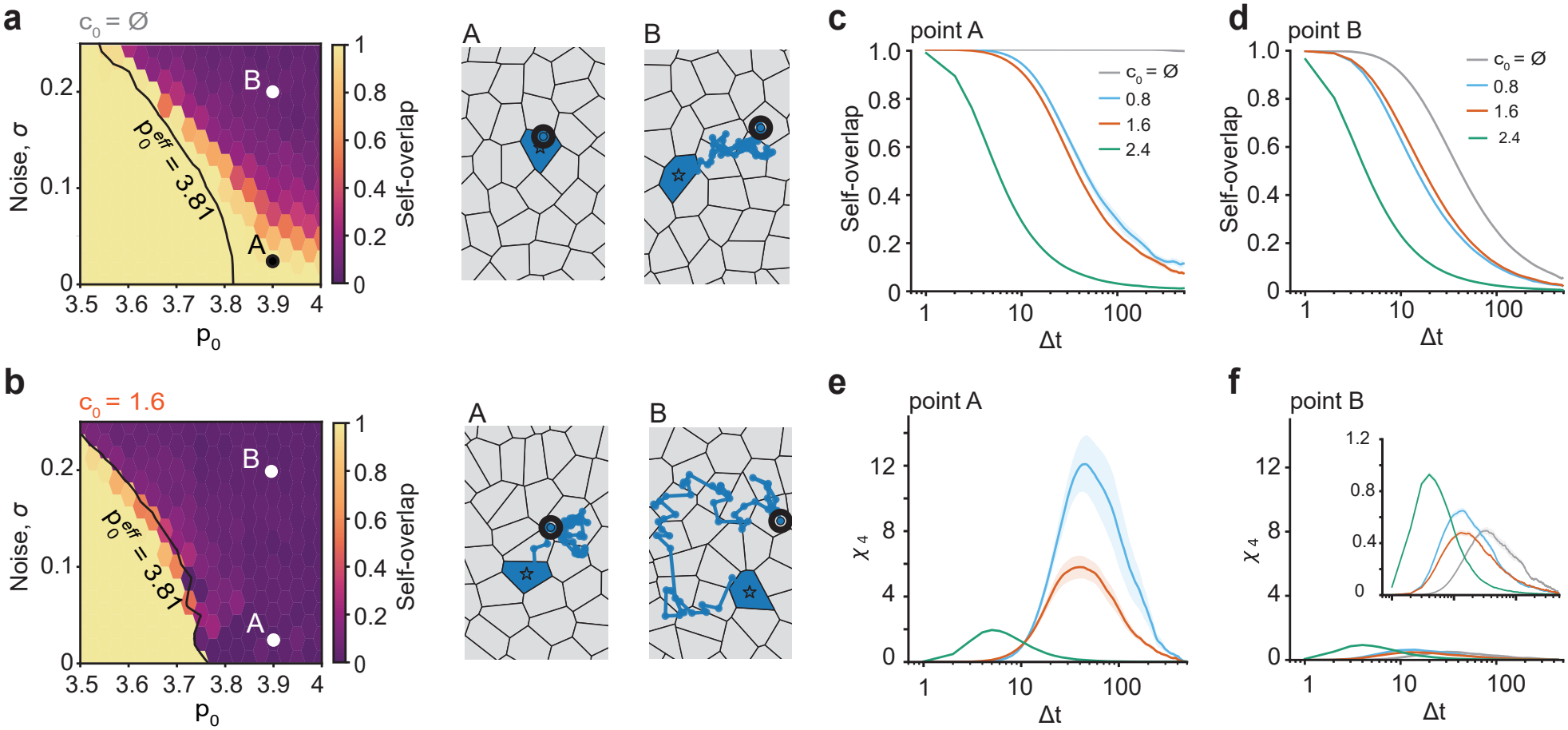
Curvature regulation fluidizes epithelial tissues and modulates dynamical heterogeneity. **a**,**b**, Self-overlap in the (*p*_0_, *σ*) phase diagram without curvature regulation (a) and with 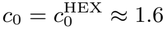 (b). Black contours indicate 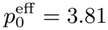, marking the expected solid-to-fluid-like transition. Representative single-cell trajectories are shown at point A (*p*_0_ = 3.9, *σ* = 0.025) and point B (*p*_0_ = 3.9, *σ* = 0.2), with circles indicating initial positions and stars indicating final positions. **c**,**d**, Self-overlap function Θ(Δ*t*) at point A (c) and point B (d) without curvature regulation (*c*_0_ = ∅, gray) and with preferred curvatures 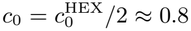 (blue), 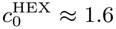(orange), and 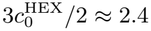 (green). **e**,**f**, Four-point susceptibility *χ*_4_(Δ*t*) at point A (e) and point B (f) for the same curvature conditions. The inset in **f** shows an expanded vertical scale. In **c–f**, Δ*t* denotes the lag time in integration steps, and curves and shaded bands represent the mean and standard error of the mean over 10 independent simulations, respectively.

To better understand the properties of this curvature-driven fluidization we investigated how dynamics of this phase is affected by varying curvature. Without curvature the self-overlap in this region exhibited only marginal drop (0.61 *±* 0.12%), Fig. 2c. However, when curvature regulation was introduced, the self-overlap decreased similarly for 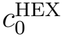 and 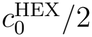, with the self-overlap relaxation time *τ*_*S*_ = 79.64 *±* 11.80 for former, and *τ*_*S*_ = 55.89 *±* 2.00 for the latter. However, for the higher curvature of 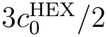 the self-overlap relaxation time was about 10 and 7 fold shorter than for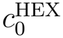 and 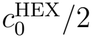, respectively Fig. 2c. As noise increased to *σ* = 0.2, the tissue with 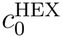 curvature had a shorter self-overlap relaxation time of *τ*_*S*_ = 22.58 *±* 0.15 in simulation time units compared with *σ* = 0.025, and a considerably shorter relaxation time than for the case without curvature regulation, *τ*_*S*_ = 63.12 *±* 0.59 in simulation time units, Fig. 2d. Interestingly, the case with 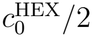 exhibited roughly 2-fold faster relaxation than in the low-noise case. The self-overlap for the higher curvature of 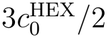 relaxed only slightly faster than in the low-noise case, Fig. 2d. Interestingly, the case with 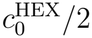 had roughly 2-fold faster relaxation time than for the low noise case.

Our simplified single-vertex analysis shows that curvature introduces an additional geometric constraints that can remain unsatisfied even when the perimeter energy is minimized and the area is close to its preferred value, see Supplementary Section I. Consequently, the curvature term can generate additional forces on vertices, while competition between curvature, area, and perimeter preferences modifies the resulting force balance. Effectively, even cells elongate, shorter edges are contracted even more, and these trigger T1 transitions, that locally affect the curvature energy landscape. If we block the T1 transitions in our simulation, thus forbidding any cellular rearrangements, the tissue remains frozen. Hence, the identified fluid-phase can be considered as active fluid in the non-equilibrium steady state.

At the same time this active fluid maintains a level of collective dynamics, as indicated by the four-point susceptibility function *χ*_4_(*t*) that quantifies fluctuations of the self-overlap function. The peak height of the *χ*_4_(*t*) might give a measure of spatially correlated dynamics present in the system, and the position of the peak together with its width provides the proxy for dynamical heterogeneity [34]. First, we see that decreasing curvature from 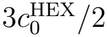 to 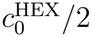, gradually increases range of spatially correlated dynamics in the tissue, Fig. 2e. The positions of the peaks are also consistent with the self-overlap relaxation times, as indicated in Fig. 2c. However, upon increasing the noise to *σ* = 0.2, the heights of *χ*_4_(*t*) peaks for 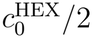and 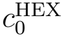 curvature decreased by more than an order of magnitude, implying that noise in the line tension significantly reduced spatial correlation in the dynamics between cells, Fig. 2f. For the 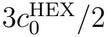 curvature the height of *χ*_4_(*t*) decreased only by half, suggesting that for curvature with a preference for sharp junctional angles the tissue is already fluidized with short range spatially correlation dynamics irrespective of noise. Finally, without imposed curvature, increasing noise fluidized the previously frozen tissue, resulting in *χ*_4_(*t*) to closely match the 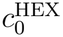 curvature, Fig. 2f.

While this analysis demonstrated that the effects of imposing 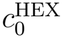 curvature at higher levels of noise are mitigated by the noise itself, whereas, for lower levels of noise, the effects of curvature dominate, it remains unclear how curvature stiffness (*K*_*C*_) contributes to the tissue dynamics. To investigate this aspect we quantified the self-overlap across the (*p*_0_, *σ*) space with *K*_*C*_ varied between 0 (no imposed curvature) and 1 (default). As a result, we found that most of the space is weakly affected by *K*_*C*_, yet in the “frozen or glassy” region of the classic vertex model, already low values of *K*_*C*_ are enough to fluidize the tissue, Fig. S6a. Inside this region, the increasing curvature stiffness with 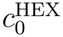 resulted in a gradual decrease of self-overlap function accompanied by a decrese of self-overlap relaxation time, Fig. S6b. In contrast, as *K*_*C*_ increased, the magnitude of *χ*_4_(*t*) increased as well, indicating that as curvature stiffness in maintaining curvature is higher, the spatial correlations in the system are also increasing, Fig. S6. Interestingly, by studying the *D*_eff_ to see how the fluidization changes with varied *p*_0_ we found that there is a clear onset of the active fluid phase around *p*_0_ *≈* 3.75. In particular, below this threshold the *D*_eff_ was low for all considered values of *K*_*C*_ and upon crossing it, the *D*_eff_ exhibited a sharp increase with respect to the *K*_*C*_ = 0 case, Fig. S6d. However, at higher *p*_0_ values (*≥* 3.9), all effective diffusion values tend to similar values, that only weakly depends on the imposed *K*_*C*_. Taken together, regulating the curvature stiffness affects the impact of curvature, yet these effects mostly manifest near the transition between solidified and fluidized regions, whereas in the active fluid region already small values of curvature stiffness could trigger curvature-related fluidization.

### Nematic ordering and bended chain-like structures as consequence of curvature

We next asked whether the observed spatially correlated dynamics induced by curvature regulation are manifested by orientational alignment of cells. To quantify this, we first used the global nematic order parameter, *S*, Methods: Data Analysis. Without imposed curvature, the global order parameter stayed close to 0 for *p*_0_ *≤* 3.8 and *σ* = 0.025, and for higher *p*_0_ reached *S ≈* 0.05, Fig. 3a. We observed a similar trend for curvature of 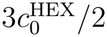, indicating that the presence of sharp cells, at least globally, does not result in the emergence of global ordering. In contrast, for 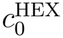, and 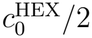 curvature *S* was on average between 0.15 and 0.2 for *p*_0_ *≥* 3.75, indicating that global orientational coherence is severely degraded, Fig. 3a. Hence, we suspected that for these curvatures, the cellular alignment takes place, but only in sub-regions of the full tissue. We verified this prediction, by estimating the mean local nematic order parameter, ⟨*S*_local_⟩. Indeed, both 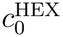 and 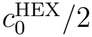 exhibited a sharp increase in ⟨*S*_local_⟩ from about 0.35 to 0.8 when *p*_0_ was increased from 3.7 to 3.75, Fig. 3b. The 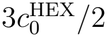 also exhibited an increase of ⟨*S*_local_⟩ for the same change in *p*_0_, but the magnitude of this increase was substantially smaller, from 0.3 to 0.5. As a baseline, the local nematic order for the no-curvature case, stayed around 0.28 for *p*_0_ *<* 3.9, and only for highly elongated cells reached 0.36, Fig. 3b. Varying the noise resulted in similar trends for both global and local ordering, Fig. S7a,b. Altogether, we concluded that curvature does not align the whole tissue along a single direction, but instead promotes local ordering, with neighboring cells forming domains of similar alignment, Fig. 3c.

**FIG. 3.**
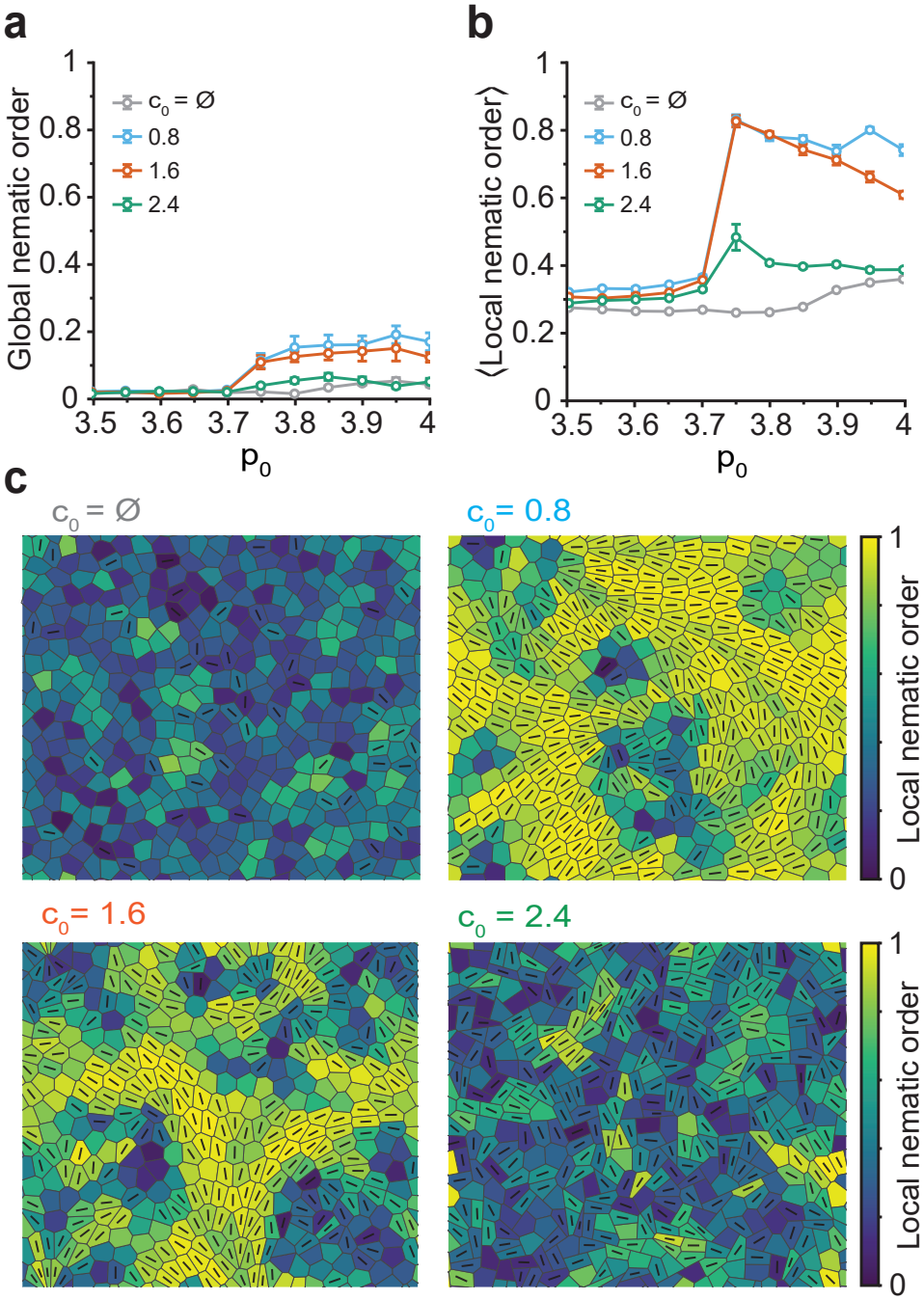
Curvature promotes local nematic ordering in epithelial tissues. **a**, Global nematic order parameter *S* as a function of preferred normalized perimeter *p*_0_ at low noise (*σ* = 0.025) without curvature regulation (*c*_0_ = ∅) and with with different preferred curvatures 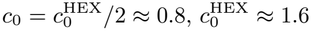, and 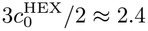. **b**, Mean local nematic order parameter *S*_loc_ as a function of *p*_0_ for the same conditions as in **a. c**, Representative tissue snapshots at *A*_0_ = 1, *p*_0_ = 3.9, and *σ* = 0.025 for *c*_0_ = ∅ and for different preferred curvatures. Cells are colored by local nematic order. Line segments indicate elongated cells (cell anisotropy *s >* 0.385) and their orientation. Measurements were obtained at the end of simulations for *N*_*c*_ = 400 cells. In **a**,**b**, curves show mean *±* SEM from 10 independent simulations per condition.

To further understand the emergence of this local ordering, we noticed that it corresponds to the transition from solidified regular tissue to curvature-induced active fluid. Specifically, the position of sharp increase in ⟨*S*_local_⟩ matches both the sharp decrease of self-overlap restricted to *σ* = 0.025, Fig. 2b, and the increase in effective diffusion, Fig. S5c. Interestingly, for 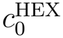curvature, the local ordering decrease as *p*_0_ is increased, Fig. 3b, suggesting that as cells become more elongated, the tissue is more fluidized with more frequent cellular rearrangements and hence the local ordering is partly lost. However, for 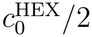, the local ordering is roughly maintained, despite the increase of *p*_0_, Fig. 3b. Consistent with this reasoning, *D*_eff_ should be lower for 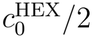 curvature and indeed as *p*_0_ increases above 3.75 the *D*_eff_ for 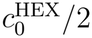 curvature stays at roughly the same level *D*_eff_ = 1.84 *±* 0.15 *×* 10^−3^, whereas for hexagonal curvature it increases from the same initial value to *D*_eff_ = 6.41 *±* 0.65 *×* 10^−3^ at *p*_0_ = 4.0 (*D*_eff_ is in the squared length unit per simulation time unit). For the 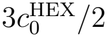 curvature the local alignment also exhibits an increase around *p*_0_ = 3.75, yet the magnitude of alignment stays low, being consistent with intense cellular rearrangements that result in high levels of cell spreading irrespective of noise, Fig. S5c. In terms of tissue dynamics, we see the curvature-induced local alignment, affects indirectly the level of fluidity, which in turn is affected by the emergence of larger domains of similarly oriented cells for 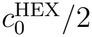 curvature as compared with 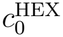curvature, Video S3. This supports the idea that constraining the curvature at the cellular level, can result in large domains of similarly oriented cells that nevertheless undergo rearrangements, fluidizing the tissue.

This observation suggested that, despite the tissue being in fluid phase, groups of cells can form long-range structures. By analyzing simulation snapshots, Fig. 3c, we noticed that elongated cells tend to form bended chain-like structures. In particular, we define a chain as a group of at least 5 elongated cells (with *s ≥* 0.385) that are neighbours through one of their two longest edges, see Methods: Data Analysis. This definition allowed us to unambiguously subdivide the tissue into chains, Fig. 4a. For 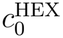curvature imposed, about 50% to 60% of cells were part of chains for *p*_0_ *>* 3.8, Fig. 4b. As noise increased, the fraction of cells within chains gradually decreased, reaching around 20% for high noise and high *p*_0_, Fig. 4b. Irrespective of noise, without curvature there were almost no chains, Fig. 4b and Fig. S8a. In addition, for low noise the chains were also longer, Fig. 4c. Lowering curvature to 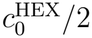 results in an even higher fraction of cells in chains, roughly 70% for above *p*_0_ *>* 3.8, Fig. S8b, with even longer chains than for 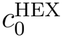, Fig. 4c. As expected from the low level of orientational alignment, for 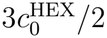 the fraction of cells in chains is low, reaching at most 20%, Fig. S8c. As noise is increased to *σ* = 0.2 at *p*_0_ = 3.9 the chain length is reduced roughly by half for 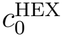 and 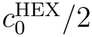, to about 6-7 cells per chain, Fig. S8d. Further, at higher noise the same chain length is observed for varied *p*_0_, indicating that noise is breaking chains into smaller fragments, Fig. S8e. Altogether, for low noise levels the preferred curvature affects the presence of chains: half- and hexagonal curvature promote chain formation, whereas one-and-a-half hexagonal curvature reduces the number of chains favoring shorter and more fragmented structures.

**FIG. 4.**
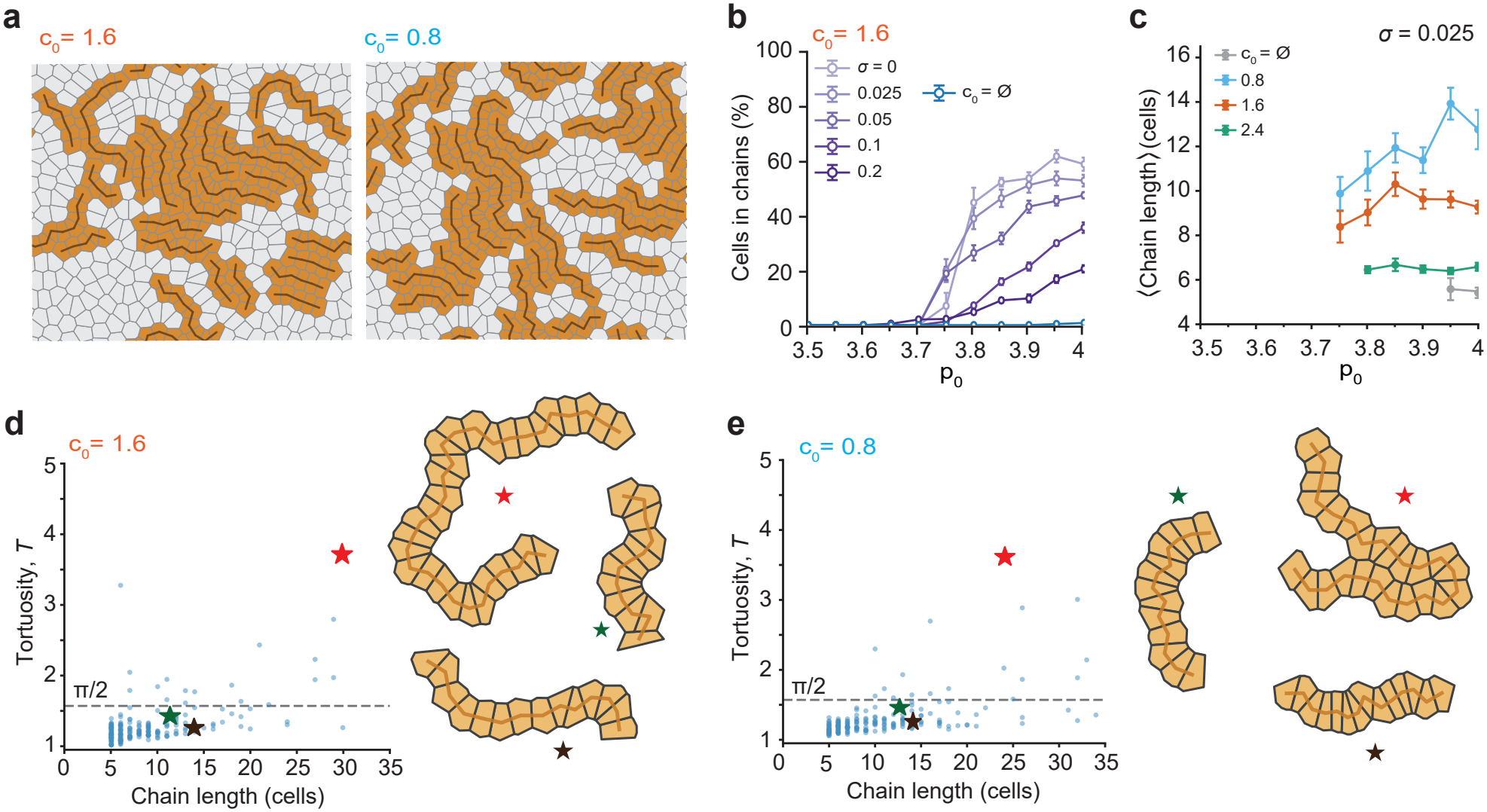
Curvature regulation promotes the formation of chain-like structures of elongated cells in epithelial tissues. **a**, Representative tissue snapshots showing chain-like structures for the vertex model with preferred curvatures 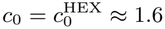(left) and 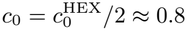 (right) at *p*_0_ = 3.9 and *σ* = 0.025. Cells belonging to chains are highlighted in orange. Chains are defined as groups of at least five elongated cells (cell anisotropy *s ≥* 0.385) connected through one of their two longest edges. **b**, Percentage of cells belonging to chains versus preferred normalized perimeter *p*_0_ without curvature regulation (*c*_0_ = ∅) at *σ* = 0.025 and with 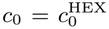 at different noise levels. **c**, Mean chain length, expressed as the number of cells per chain, versus *p*_0_ at low noise (*σ* = 0.025) for *c*_0_ = ∅ and preferred curvatures 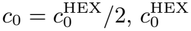, and 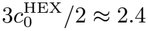. **d**,**e**, Chain tortuosity *T* versus chain length for 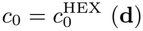 and 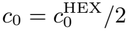 (**e**) at *p*_0_ = 3.9 and *σ* = 0.025. Each point represents an individual chain, pooled from 10 independent simulations. Dashed horizontal lines indicate *T* = *π/*2, and colored stars identify representative chains illustrated alongside each plot. Measurements were obtained at the end of simulation for *N*_*c*_ = 400 cells. In **b**,**c**, curves show mean *±* SEM from 10 independent simulations per condition.

To assess the level of chain bending, we examined the geometry of individual chains by comparing tortuosity for a given chain size. We define tortuosity as the ratio of chain length to the end-to-end cells distance, Methods: Data Analysis. For 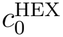 curvature the median tortuosity is 1.21, and 11.68% of chains have tortuosity above *π/*2, Fig. 4d. For 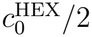 curvature most of the detected chains have tortuosity values around 1.3 (median tortuosity=1.23), indicating they are weakly curved, Fig. 4e. However, 13.43% of chains have tortuosity above *π/*2, corresponding to structures more bended than a semicircular arc, Fig. 4e. In Fig. 4a we highlight some of these structures to indicate their relative position in the tissue. These structures exhibit a zoo of behaviours, with majority of chains to be weakly bended over distances of several cells, through arc-like cell assemblies, to winding, hairpin-like or rosette resembling multicellular structures, Fig. 4a,d,e. Interestingly, the tortuosity for 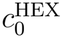 and 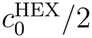 exhibits increase as noise is increased with respect to no noise scenario, yet for higher noise levels these differences are reduced, Fig. S8f. Further, for 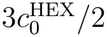 the chains are also tortuous, yet shorter and fewer than for other considered curvatures, Fig. S8g,e.

Finally, we wanted to investigate how these structures change over time. We hypothesized that either these chain-like structures slide along each other, or alternatively, the geometrical frustration is accumulated at specific points of the tissue, triggering sudden cellular rearrangements. By analysing videos for all considered curvatures, we found that the latter scenario takes place for lower curvature, Video S4. The chains undergo rearrangements that often take place as abrupt events, localized around points where cell vertices are in close proximity, and result in tissue reorganization at intermediate spatial scales of a few cells. As curvature is increased to 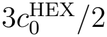, that results in preference of sharp cells, the domains of similarly aligned cells rather slide on each other, than are bended in turbulent-like flows characteristic of lower curvatures, Video S4. This observation is consistent with short relaxation time, Fig. 2c, and short-ranged cellular correlations, Fig. 2e, for the 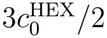. Altogether, introducing local curvature preference does not only affect the cell morphology but also tissue-wide dynamical heterogeneity.

## DISCUSSION

In this work, we introduce curvature regulation into the active vertex model to investigate how local geometrical constraints influence epithelial tissue morphology, dynamics, and collective organization. While classic vertex models have extensively characterized cellular morphology through quantities such as shape index, elongation, anisotropy, and polygonal class [4–6, 26], the role of local junctional angles has received comparatively little attention. By quantifying the fraction of sharp cells in simulated and experimental tissues, we demonstrate that tissues with similar effective shape indices can exhibit substantially different local geometries at tricellular junctions. Comparisons with experimentally segmented epithelia [21, 23, 25] further indicate that curvature regulation, together with line-tension fluctuations, provides additional control over cellular morphology and improves agreement with experimental observations under the conditions investigated.

Beyond regulating cellular morphology, curvature introduces significant changes in tissue dynamics. Remarkably, it promotes fluid-like behavior even in parameter regimes associated with slow, glassy-like relaxation in the classical model. This is particularly interesting because additional restrictions on cellular rearrangements have previously been shown to slow tissue relaxation and promote solid-like behavior [35]. Previous studies of vertex models have established the relationship between preferred cell geometry and tissue rigidity, identifying the role of cell shape in controlling solid–fluid transitions[7, 9, 26]. Other studies have highlighted slow relaxation and dynamical heterogeneity in glassy tissue configurations, emphasizing the importance of collective cellular rearrangements [34, 36]. In our model, the additional constraint at tricellular junctions introduces competing geometric preferences, generate a new force acting on the vertex *facilitate* rearrangements in otherwise slowly relaxing tissues, glassy-like dynamics. At the tissue level, this is demonstrated by changes in the position, width and height of the peaks of the four-point dynamical susceptibility, *χ*_4_(*t*), indicating that lower curvatures exhibit slower relaxation and greater dynamical heterogeneities, as compared with higher curvatures, resulting in an order of magnitude faster relaxation with reduced dynamical correlation. These findings suggest that local geometrical preferences can provide an additional mechanism for controlling tissue dynamics beyond classic regulation through preferred perimeter and cellular activity. Previous studies have also demonstrated that cell division and apoptosis can suppress glassy dynamics in confluent tissues [37], whereas the fluidization observed here occurs without these processes.

Together, these findings highlight local junctional geometry as a complementary morphological descriptor beyond conventional cell-shape measures. Previous studies have shown that incorporating cell anisotropy and packing disorder improves predictions of tissue rearrangements beyond shape index alone [38]. This motivates further investigation of the temporal evolution of junctional angles in experimental epithelia and their relationship with shape index, anisotropy, and tissue dynamics [15, 39]. Comparing both morphological and dynamical properties between experiments and models could further clarify the relevance of junctional geometry to tissue mechanics [35].

Another important consequence of curvature regulation is the emergence of elongated cells exhibiting local and global nematic ordering. The relationship between cell elongation, orientational (geometrical) alignment, and tissue remodeling has been extensively investigated during convergent extension, particularly in the Drosophila germband, as well as during gastrulation in vertebrate embryos [29, 38, 40, 41]. Our numerical results, supported by a simplified analytical model, show that preferred curvature promotes cellular elongation. However, as the simulated tissue is constrained to a fixed box with double-periodic boundary conditions, and curvature introduces geometrical constraints at junctional angles, the cells are subject to bend deformations. This opens several directions for investigating the relationship between cellular geometry and collective alignment. In particular, a more detailed characterization of the nematic director field could reveal how splay and bend deformations [42, 43] develop, propagate, and interact with tissue rearrangements.

Another intriguing outcome of our simulationsthe emergence of multicellular chain-like structures extending across several neighbouring cells with varying degrees of tortuosity. These structures emerge mostly for hexagonal and lower curvatures in previously glassy-like region of the classic vertex model, and are rarely observed without curvature regulation. Their emergence suggests that curvature regulation can promote multicellular organization beyond individual morphology and local nematic alignment. We characterize these patterns through their geometrical properties, particularly tortuosity, and observe configurations resembling lumen-like arrangements where cells form a ring around a central region [44, 45]. Although their direct biological counterparts remain to be established, these *in silico* patterns provide framework for investigating how local geometrical preferences contribute to multicellular organization.

The potential significance of these chains extends beyond their geometric appearance. Unlike elongated particles in conventional liquid-crystalline systems [46], epithelial cells share interfaces containing adhesion molecules [47], cytoskeletal connections [48], and mechanosensitive junctional components [49]. Consequently, the organization of neighboring cells into chains through their elongated interfaces could spatially correlate mechanical anisotropy across multiple cells, potentially influencing junctional tension distributions and creating preferential pathways for intercellular force transmission [29, 50]. Previous experimental studies have demonstrated that intercellular stresses can exhibit spatial correlations extending across multiple cells [51], while the range of force transmission depends on cellular contractility and mechanical coupling [52, 53]. These findings motivate investigating whether the extended connectivity of elongated cell interfaces in our simulations could influence the spatial organization and propagation of mechanical stresses. Since T1 transitions require cell-cell interfaces to shrink below a critical length, the elongated interfaces connecting cells within chains may be less susceptible to neighbor exchanges than their shorter interfaces. This could introduce directional differences in cellular rearrangements, while regions of strong chain bending or intersections may exhibit distinct local rearrangement dynamics. In our simulation, we observed strongly bent chains, including hairpin-like configurations that may distort the nematic director field, although their correspondence to topological defects remains to be established [29, 50, 54]. Determining whether T1 transitions preferentially occur near regions of strong chain bending, and whether these rearrangements subsequently influence chain geometry, represents an interesting direction for future investigation.

Nevertheless, the microscopic mechanisms underlying curvature-induced fluidization remain to be fully established. Further analysis of curvature-dependent forces, local stresses, junctional tensions, tissue elasticity, and T1 transition energetics could clarify whether curvature regulation shifts the underlying solid–fluid phase boundary or primarily accelerates relaxation in kinetically arrested configurations. From a biological perspective, although existing studies highlight the importance of junctional geometry and mechanics, the proposed role of curvature regulation in tissue fluidization requires further experimental investigation guided by quantitative model predictions.

The present implementation remains restricted to two-dimensional tissues with periodic boundary conditions and excludes processes such as cell division, growth, and out-of-plane deformation. A further limitation is the absence of a systematic phase diagram using the preferred curvature *c*_0_ as an independent control parameter. While our results reveal substantial effects of curvature regulation, its influence across the combined parameter space of *c*_0_, preferred perimeter, and fluctuations of the line tension has not been fully mapped.

Biologically, our results highlight that the mechanical properties of regions close to tricellular junctions can influence tissue dynamics in addition to the cortical tension along cell edges. Whereas classic vertex models treat tricellular junctions as simple mathematical points, living cells actively regulate junctional geometry and mechanical tension through the finite rigidity of the actomyosin cortex [14], the adhesion molecule Sidekick [15, 16], the mechanosensitive recruitment of vinculin to anchor the actomyosin network under stress [17], and apical microtubule marginal bands that resist contractile forces [19]. Our comparison with fruit fly [21], EpiCure [23, 24] and mouse spinal cord [25] datasets demonstrates that accounting for this local junctional rigidity improves the model’s ability to reproduce the morphology of real elongated tissues. Moreover, our model suggests that developing epithelia can tune tricellular junction stiffness (*K*_*C*_) and preferred junctional curvature (*c*_0_) to remain fluid and undergo cellular rearrangements even at low levels of internal line-tension noise, while simultaneously organizing into coherent, chain-like nematic domains. Perturbing these tricellular junction complexes or microtubule structures in vivo could shift tissues toward the classic no-curvature regime, increasing the fraction of sharp angles in elongated cells and suppressing the formation of cooperative cellular chains.

Overall, our findings demonstrate that local curvature regulation can influence epithelial organization across multiple scales, from cellular morphology and junctional geometry to tissue fluidization, nematic ordering, and the emergence of multicellular chain-like structures. By extending the classical vertex model to incorporate local junctional geometry, our framework offers new opportunities to investigate how curvature-dependent forces influence tissue mechanics, cellular rearrangements, and collective organization during epithelial morphogenesis.

## METHODS

### Simulations

#### Vertex model

We consider a two-dimensional apical vertex model in which cells are represented as polygons that tile the tissue. The mechanical energy of the simulated tissue is given by

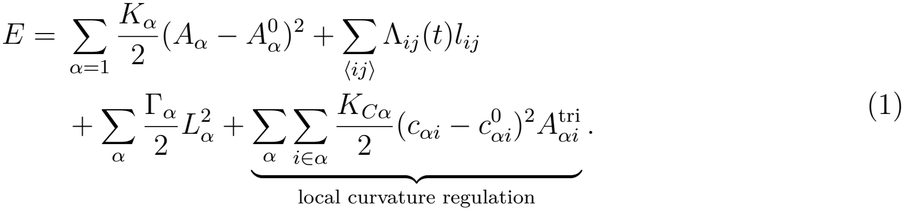

Here, *α* = 1, …, *N*_*c*_ enumerates all cells, and *i* = 1, …, *N*_*v*_ enumerates all tissue vertices. The edge sum runs over all edges. The first term represents area elasticity, where *K*_*α*_ is the area elasticity coefficient, *A*_*α*_ is the area of cell *α*, and 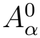 is its preferred area. The second term represents the contribution of line tension, where Λ_*ij*_(*t*) is the time-dependent line tension of the edge connecting vertices *i* and *j*, with length *l*_*ij*_. The third term represents cortical contractility, where Γ_*α*_ is the contractility coefficient of cell *α*, with perimeter *L*_*α*_. The second and third terms account for the competition between cell–cell adhesion and cortical tension. These first three terms are standard in vertex models[5, 6, 25, 27, 55]

The local curvature regulation introduced in this study quantifies the local energy cost of deviations from the preferred curvature at each cell junctional angle. Here, *K*_*Cα*_ is the curvature rigidity coefficient of cell *α, c*_*αi*_ is the local curvature at vertex *i* of cell *α*, and 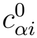 is its preferred curvature. The quantity 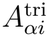 is the area of the triangle formed by this vertex and its two neighbouring vertices (Fig. 1a). The magnitude of the local curvature is 1*/r*_*αi*_, where *r*_*αi*_ is the radius of the circular arc passing through these three vertices. The curvature is positive, *c*_*αi*_ = 1*/r*_*αi*_, for locally convex and negative, *c*_*αi*_ =−1*/r*_*αi*_, for locally concave arc. If all three vertices constituting the triangle are collinear, then *c*_*αi*_ = 0 and 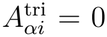 0. The triangle-area weighting was therefore adopted. Furthermore, since curvature has dimensions of inverse length, the product 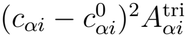 is dimensionless, ensuring that *K*_*Cα*_ has dimensions of energy. We calculate the total curvature energy of each cell by summing the local curvature contributions over its vertices, and subsequently sum over all cells. Equivalently, this corresponds to summing the three cell-specific curvature contributions associated with each tricellular junction.

To simplify, we assume that parameters are the same for each cell (*K*_*α*_ = *K*, Γ_*α*_ = Γ), for each edge (Λ_*ij*_(*t*) = Λ, in the reference energy; time dependence is introduced below), and for each vertex (*K*_*Cα*_ = *K*_*C*_), with preferred area 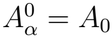 and preferred curvature 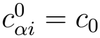. Using 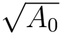 as the length scale and 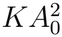 as the energy scale, the dimensionless reference energy can be written as [3, 27]:

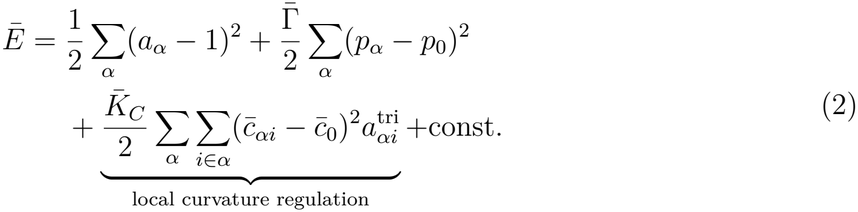

Here, *a*_*α*_ = *A*_*α*_*/A*_0_ (dimensionless cell area), 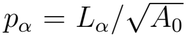 (dimensionless cell perimeter),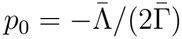, with elasticity coefficient *K* absorbed into normalized parameters 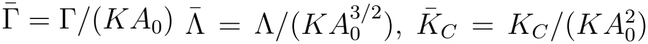,. As we also wanted to non-dimensionalize the triangle area in the curvature term, we set 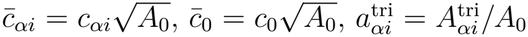. Without loss of generality we could set *A*_0_ = 1 and *K* = 1 and omit bars from dimensionless quantities below. In order to reduce the parameter space for the computational screen, we further fix Γ = 1, thus assigning equal elastic coefficients to the area and perimeter terms in eq. (2). This also results in *p*_0_ =−Λ*/*2, or equivalently to Λ =−2*p*_0_. The eq. (2) is strictly valid for the scenario without noise in the internal line tension.

However, in the simulations, individual line tensions fluctuate around the reference value Λ_0_, such that Λ_*ij*_(*t*) = *δ*Λ_*ij*_(*t*) + Λ_0_. Consequently, the energy in eq. (2) includes an additional contribution 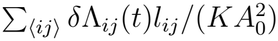 where *δ*Λ_*ij*_(*t*) = Λ_*ij*_(*t*)− Λ_0_.

### Noise in the line tension

We consider fluctuations in the internal line tension that follow an Ornstein–Uhlenbeck process,

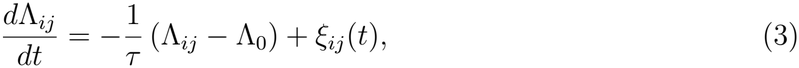

where *τ* is the correlation time and Λ_0_ =−2*p*_0_ is the uniform reference line tension in dimensionless units. The noise *ξ*_*ij*_(*t*) is Gaussian white noise, with *⟨ξ*_*ij*_(*t*)*⟩* = 0 and 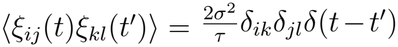, where *σ* is the stationary standard deviation of the continuous-time line-tension process. The discretization follows Euler–Maruyama scheme described in [25, 56].

### Vertex dynamics

The motion of vertices is determined from overdamped dynamics, in which the velocity of each vertex is proportional to the net mechanical force acting on it:

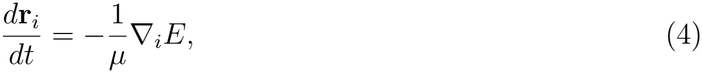

where **r**_*i*_ denotes the position of vertex *i, µ* is the drag coefficient, and−∇_*i*_*E* is the total mechanical force acting on the vertex. The derivation and numerical implementation of the curvature forces are provided in Supplementary Section II.

### Vertex model implementation

The model is based on the Python implementation of Bocanegra-Moreno et al. [25], following the earlier implementation of [55]. We simulate a confluent tissue of *N*_*c*_ = 400 cells with periodic boundary conditions in both directions and a fixed simulation-box area. Cell growth and division are not included. The tissue is initialized as a 20 *×* 20 array of regular hexagons with slightly perturbed vertex positions. Cell rearrangements occur through T1 transitions. Each simulation is run for 5.5 *×* 10^5^ time steps, with the first 0.5 *×* 10^5^ steps discarded as thermalization. Numerical settings and simulation parameters are provided in Supplementary Section III, and Table S2.

### Data Analysis

#### Experimental epithelial datasets and morphological analysis

We analyzed publicly available datasets from developing *Drosophila melanogaster* pupal wings (wild type 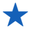 and Dumpy mutant 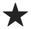) [21, 22], the EpiCure collection [23, 24], and the developing mouse neural tube at embryonic day 11.5 (E11.5) (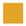) [25]. The EpiCure datasets included quail gastrulating tissue (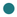) [57], *Drosophila* pupal abdominal epithelium (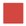) [58], *Drosophila* pupal notum epithelium (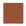) [59], and adult zebrafish telencephalon (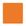) [60]. These datasets encompass diverse epithelial tissues across different species and developmental stages. Further details of the original studies, including their corresponding publications and data sources, are provided in Table S2.

For the wing and EpiCure datasets, we developed a common framework to reconstruct cell polygons from segmented images, representing cell–cell interfaces as straight edges connecting inferred junctions. Only complete interior polygons were retained, with dataset-specific boundary exclusions to reduce reconstruction artifacts. All analyzed frames were manually inspected by comparing reconstructed polygons with the corresponding segmentation and available reference images. Using the same definitions as in the simulations, we calculated the mean effective shape index, mean cell anisotropy, and fraction of sharp cells. For comparison with simulations, wing measurements were averaged over consecutive 30-frame groups, while EpiCure measurements were averaged over each movie, with temporal variability represented by the standard deviation across frames. Mouse neural tube measurements were not averaged across tissue regions. Further details of the reconstruction, quality control, and averaging procedures are provided in Supplementary Section IV.

#### Tissue morphology analysis

A cell is classified as a sharp cell if it has at least one interior angle between consecutive edges smaller than 90^*°*^. The fraction of sharp cells is calculated as

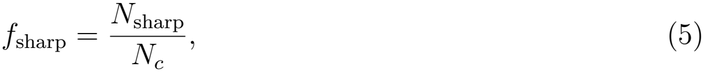

where *N*_sharp_ is the number of sharp cells and *N*_*c*_ is the total number of analyzed cells.

Cell anisotropy of cell *α* is calculated from a vertex-based shape tensor ***M***_*α*_, following vertex-model studies [61]:

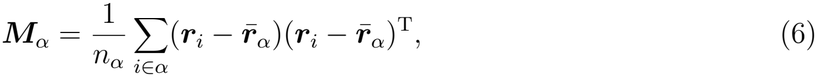

where *n*_*α*_ is the number of vertices of cell *α* and 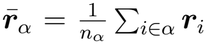 is the mean position of its vertices. The anisotropy is defined as

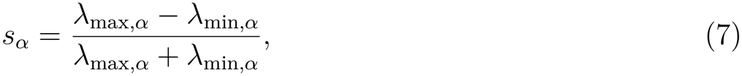

where *λ*_max,*α*_ and *λ*_min,*α*_ are the largest and smallest eigenvalues of ***M***_*α*_, respectively. This measure is zero for an isotropic vertex distribution and approaches one for a strongly elongated cell. The mean cell anisotropy is calculated as 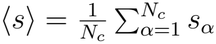.

The tissue-averaged effective shape index is calculated as

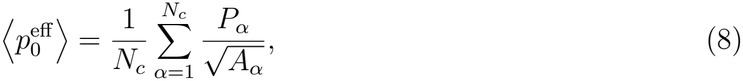

where *P*_*α*_ and *A*_*α*_ are the perimeter and area of cell *α*, respectively.

### Tissue dynamics

To characterize tissue dynamics, we calculated the self-overlap function, mean-squared displacement (MSD), effective diffusion coefficient, and four-point susceptibility. All dynamical quantities were obtained from unwrapped cell-center trajectories over simulation generations 50–550, corresponding to integration steps 5.0 *×* 10^4^–5.5 *×* 10^5^. Configurations were recorded every 1000 integration steps, as described in Supplementary Section III. For each simulation, we considered a fixed cohort of cells with valid center coordinates throughout the analysis interval.

To remove the overall translational drift of the tissue, we defined the drift-corrected displacement of cell *α* as

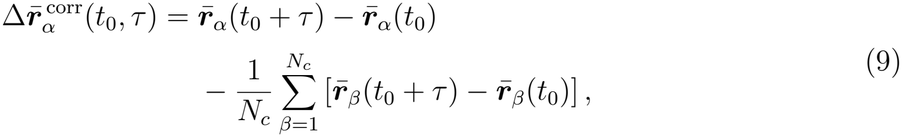

where 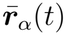 denotes the center position of cell *α* at time *t, N*_*c*_ is the number of cells in the fixed analysis cohort, *t*_0_ is the starting time, and *τ* is the elapsed time between two observations. The second term subtracts the mean displacement of the analyzed cells. For the reference-based measurements, the starting time was fixed at generation 50 (*t*_0_ = *t*_ref_ = 50), with *τ* ranging from 0 to 500 in increments of one simulation time unit.

The reference-based self-overlap is defined as

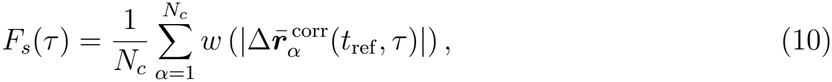

where *w*(*r*) = 1 for *r < b* and zero otherwise. We use a displacement cutoff *b* = 0.5 in units of 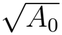, corresponding to half the characteristic cell length, consistent with the convention used by Sussman *et al*. [34]. The self-overlap measures the fraction of cells whose drift-corrected displacement from their reference positions remains below this threshold. For the phase diagrams, we report the self-overlap at the end of the observation window, *F*_*s*_(500), corresponding to generation 550.

The mean-squared displacement is calculated as [62]

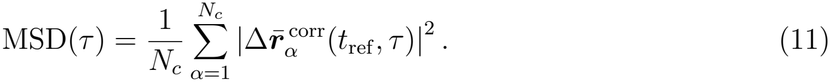

The effective diffusion coefficient *D*_eff_ was estimated from a linear fit to the MSD, MSD(*τ*) = *mτ* + *B*, over the full analysis interval (0 *≤ τ ≤* 500), with *D*_eff_ = *m/*4 in two dimensions. The coefficient is expressed in units of *A*_0_ per simulation time unit and provides a finite-time measure of cellular mobility.

To further investigate tissue relaxation and dynamical heterogeneity, we selected three representative points in the (*p*_0_, *σ*) parameter space: A (*p*_0_ = 3.9, *σ* = 0.025), B (*p*_0_ = 3.9, *σ* = 0.2), and C (*p*_0_ = 3.6, *σ* = 0.025). At each point, we examined the classical vertex model (*K*_*C*_ = 0) and three curvature-regulated conditions 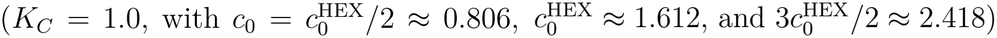.

For these selected conditions, we calculated the drift-corrected self-overlap using multiple starting times for each lag time *τ*, ranging from 1 to 491 simulation time units in increments of one:

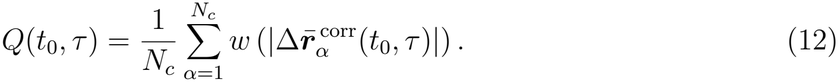

The time-origin-averaged self-overlap is defined as

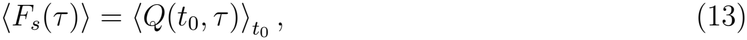

and the four-point susceptibility as

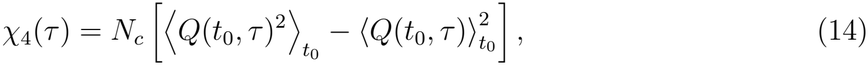

where 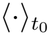 denotes averaging over the available starting times for a given lag *τ*. The four-point susceptibility quantifies fluctuations in collective cell mobility and provides a measure of dynamical heterogeneity.

Both *F*_*s*_(*τ*) and *χ*_4_(*τ*) were calculated independently for each simulation using generations 50–550. The susceptibility was evaluated from fluctuations across time origins within each simulation before averaging over independent simulations. For each parameter combination, the resulting curves were averaged over 10 independent simulations, with shaded bands representing the standard error of the mean.

### Nematic ordering and chain-like structures

To quantify orientational ordering, we calculated global and local nematic order parameters. The geometrical orientation *θ*_*α*_ of each cell was obtained from the eigenvector corresponding to the largest eigenvalue of its vertex-based shape tensor. Cell-shape directors have previously been used to characterize nematic organization in epithelial vertex models [61]. The global nematic order parameter is defined as

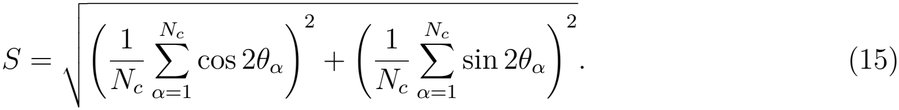

The factor of two accounts for the head–tail symmetry of nematic directors. To quantify local alignment, we define

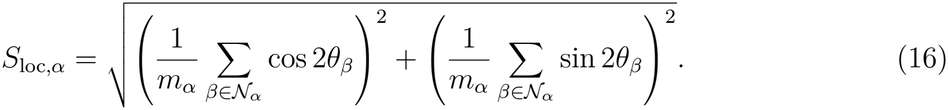

where *N*_*α*_ contains cell *α* and its neighbors obtained from a Delaunay triangulation of cell centers with periodic boundary conditions, and *m*_*α*_ is the number of cells in this set. Delaunay edges longer than 0.12(*L*_*x*_ + *L*_*y*_)*/*2 were excluded, where *L*_*x*_ and *L*_*y*_ are the simulation-box dimensions. The tissue-averaged local nematic order is calculated as

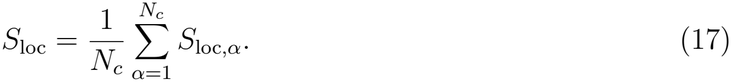

All cells were weighted equally, regardless of their anisotropy. The sensitivity of local nematic order to the Delaunay distance cutoff was tested using four cutoff values (0.08, 0.10, 0.12, and 0.15 times the mean simulation-box dimension) at three parameter points (*p*_0_, *σ*) = (3.9, 0.025),(3.9, 0.2), and (3.6, 0.025), for the classical vertex model (*K*_*C*_ = 0) and three curvature-regulated conditions 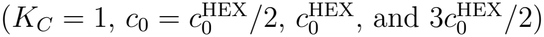, comprising 120 independent simulations (*n* = 10 per condition). For each simulation, we calculated the absolute deviations and their relative magnitudes from the reference cutoff of 0.12 and averaged them over the 10 realizations. Across all tested conditions and cutoffs, these averages did not exceed 0.00175 and 0.47%, respectively, indicating robustness to the choice of distance cutoff within the tested range.

We identified chain-like structures using cell anisotropy and shared interfaces. Cells were classified as elongated when *s*_*α*_ *≥* 0.385, corresponding to a shape-tensor aspect ratio 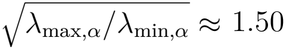. Two elongated cells were connected when they shared an interface that was among the two longest edges of each cell. A chain-like structure was defined as a connected component containing at least five elongated cells.

For the final snapshot of each simulation, the fraction of cells belonging to chain-like structures, *f*_chain_, was calculated and expressed as a percentage. The mean chain length was calculated by dividing the total number of cells belonging to chains by the total number of detected chains. When no structures were detected, *f*_chain_ = 0 and the mean chain length was undefined. To quantify the tortuosity of chain-like structures, we calculated their tortuosity as

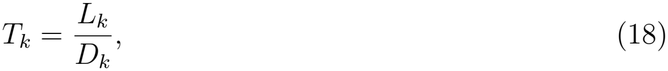

where *L*_*k*_ is the path length through the centers of consecutive cells in chain *k*, and *D*_*k*_ is its end-to-end distance. Values close to one indicate nearly straight chains, whereas larger values indicate more tortuous chains. For comparison, an ideal semicircular arc has tortuosity *π/*2 *≈* 1.57.

## ACKNOWLEDGEMENTS

MSGN, SS and MZ were supported by the National Science Center, Poland (2021/42/E/NZ2/00188). SS was supported by the National Science Center Poland (2025/59/D/ST3/03546). AK is supported by the European Research Council under Horizon Europe: grant 101044579. We gratefully acknowledge the Polish high-performance computing infrastructure PLGrid (HPC Center: ACK Cyfronet AGH) for providing computer facilities and support within computational grant no. PLG/2025/018755.

## Notes

### Competing Interest Statement

The authors have declared no competing interest.

