## Supplementary Materials for "Curvature regulation in vertex model reveals active fluid phase with long-range multicellular structures"

#### SUPPLEMENTAL SECTIONS

#### I. MINIMIZATION OF ENERGY FOR SINGLE CELL

We consider the dimensionless energy of a single cell

$$E_{\text{single}} = \frac{1}{2}(a-1)^2 + \frac{1}{2}(p-p_0)^2 + \frac{1}{2}\sum_i (c_i - c_0)^2 a_i^{\text{tri}}, \tag{S1}$$

which is, up to a constant, equivalent to Eq. (2) from the main text with $\bar{\Gamma} = 1$ and $\bar{K}_C = 1$, and we omit bars over curvatures. Here, $a$ denotes the cell area, $p$ is the cell perimeter, and $c_i = 1/r_i$ is the curvature at the $i$-th vertex of the considered cell.

We will show that by considering a hexagonal cell with unit area ($a = 1$) that is inscribed in a circle of radius $r$, the $p_0$ that minimizes the energy of the cell can be analytically derived for a class of hexagonal shapes with two symmetry axes, Fig. S9a. First, we notice that for a polygon that is inscribed in the circle with radius $r = 1/c_0$, the curvature term is equal to zero for all individual vertices. Hence, we are left with minimizing the area and perimeter terms. Second, we calculate the area of the cell as $a = h(w + 2r) = 2h\left(\sqrt{r^2 - h^2} + r\right)$, and solve for $a = 1$. The resulting $h$ can be obtained in a closed form (with the assistance of Mathematica) as

$$h_{\pm} = \frac{1}{2}\left(\sqrt{y} \pm \sqrt{\frac{2r}{\sqrt{y}} - y}\right),$$

where $y$ is the only real root of the resolvent

$$y = \sqrt[3]{\frac{r^2}{2} + \sqrt{\frac{r^4}{4} - \frac{1}{27}}} + \sqrt[3]{\frac{r^2}{2} - \sqrt{\frac{r^4}{4} - \frac{1}{27}}}.$$

However, we additionally need to have two conditions fulfilled: (i) $r > h > 0$, which is a consequence of the geometrical construction, and (ii) $r \geq \sqrt{2}/3^{3/4} = r_{\text{HEX}}$, meaning that the radius needs to be not smaller than the minimal radius of a circle that can encompass the regular hexagon of area 1. Hence, $h_-$ always exists for $r \geq r_{\text{HEX}}$ and $h_+$ exists only for $1/\sqrt{2} \geq r \geq r_{\text{HEX}}$; the upper limit corresponds to a square with $u = 1$ and $w = 0$, where two edges contract to points, and the lower limit is for regular hexagon, so $u = w = r_{\text{HEX}}$, Fig. S9b

Finally, we are left with calculating $p_0$ that minimizes the perimeter term, but $p_0$ is already determined by $r$ and $h$ for a hexagon with unit area:

$$p_0 = 2w + 4u, \tag{S2}$$

where $w = 2\sqrt{r^2 - h^2}$ and $u = \sqrt{\left(r - \frac{w}{2}\right)^2 + h^2}$. Substituting $h_{\pm}$ for $h$, the $p_0$ only depends on $r$, or equivalently on $c_0 = 1/r$, see Fig. S9c. Further, if we set $h = r \sin \phi$ and consider small angles, the shortest edge is $u \approx h$ up to the 2nd order term in the Taylor series expansion around $\phi = 0$. Similarly, the longer edge is $w \approx 2r - r\phi^2$. Hence, the hexagonal cell can be approximated as a as a rectangle with two longer $w$ and two shorter $2h$ edges, with $p_0 \approx 4r + 4h - 2r\phi^2 = 4r + 4r\phi - 2r\phi^2$. For $\phi \to 0$ this results in a lower bound on $p_0$ as $p_0 > 4/c_0$, which holds for any centrally symmetric inscribed polygon.

#### II. LOCAL CURVATURE-FORCE DERIVATION AND IMPLEMENTATION

We first derive the force contribution associated with a single local curvature penalty, defined by three consecutive vertices along a cell boundary. The derivative is taken with respect to the position of the middle vertex, while its two neighboring vertices are held fixed. The cell index is omitted below for simplicity.

##### A. Local geometry

Let $\boldsymbol{r}_A$, $\boldsymbol{r}_R$, and $\boldsymbol{r}_B$ denote the positions of previous, current, and next vertices, respectively. The triangle side lengths are

$$\ell_p = |\boldsymbol{r}_R - \boldsymbol{r}_A|, \qquad \ell_n = |\boldsymbol{r}_R - \boldsymbol{r}_B|, \qquad b = |\boldsymbol{r}_B - \boldsymbol{r}_A|. \tag{S3}$$

The unit vectors pointing toward the middle vertex are

$$\hat{\boldsymbol{u}}_p = \frac{\boldsymbol{r}_R - \boldsymbol{r}_A}{\ell_p}, \qquad \hat{\boldsymbol{u}}_n = \frac{\boldsymbol{r}_R - \boldsymbol{r}_B}{\ell_n}. \tag{S4}$$

The signed triangle area is

$$S = \frac{1}{2} \left[ (x_R - x_A)(y_B - y_A) - (y_R - y_A)(x_B - x_A) \right], \tag{S5}$$

and its nonnegative area is $A = |S|$. The signed local curvature is

$$c = \frac{4S}{\ell_p \ell_n b}. \tag{S6}$$

For counterclockwise cell boundaries, convex corners have positive curvature and concave corners have negative curvature. For a nondegenerate triangle, $|c| = 1/r$, where $r$ is the circumradius.

##### B. Local curvature force

The curvature penalty at the middle vertex is

$$E_{\text{loc}} = \frac{K_C}{2} A (c - c_0)^2, \tag{S7}$$

where $K_C$ is the curvature rigidity coefficient and $c_0$ is the preferred curvature. Its force contribution is

$$\boldsymbol{f}_R^{\text{loc}} = -\nabla_{\boldsymbol{r}_R} E_{\text{loc}}. \tag{S8}$$

Applying the product rule gives

$$\begin{aligned} \nabla_{\boldsymbol{r}_R} E_{\text{loc}} = {} & \frac{K_C}{2} (c - c_0)^2 \nabla_{\boldsymbol{r}_R} A \\ & + K_C A (c - c_0) \nabla_{\boldsymbol{r}_R} c. \end{aligned} \tag{S9}$$

For $S \neq 0$, the area gradients are

$$\nabla_{\boldsymbol{r}_R} S = \frac{1}{2} \begin{pmatrix} y_B - y_A \\ x_A - x_B \end{pmatrix}, \qquad \nabla_{\boldsymbol{r}_R} A = \text{sgn}(S) \nabla_{\boldsymbol{r}_R} S. \tag{S10}$$

Since $b$ remains fixed when the middle vertex moves, the curvature gradient is

$$\nabla_{\boldsymbol{r}_R} c = \frac{4}{\ell_p \ell_n b} \nabla_{\boldsymbol{r}_R} S - c \left( \frac{\hat{\boldsymbol{u}}_p}{\ell_p} + \frac{\hat{\boldsymbol{u}}_n}{\ell_n} \right). \tag{S11}$$

##### C. Implementation using side lengths

The force contribution associated with the local curvature penalty can equivalently be expressed in terms of derivatives with respect to the two adjacent side lengths:

$$\boldsymbol{f}_R^{\text{loc}} = -D_p \hat{\boldsymbol{u}}_p - D_n \hat{\boldsymbol{u}}_n, \tag{S12}$$

where $D_p = \partial E_{\text{loc}}/\partial \ell_p$ and $D_n = \partial E_{\text{loc}}/\partial \ell_n$, with $b$ and the local orientation fixed.

Applying the chain rule to the local curvature energy, the derivatives with respect to the adjacent side lengths can be expressed as

$$\begin{aligned} D_p &= \frac{K_C}{2}(c - c_0)\left[(3c - c_0)\frac{\partial A}{\partial \ell_p} - \frac{2Ac}{\ell_p}\right], \\ D_n &= \frac{K_C}{2}(c - c_0)\left[(3c - c_0)\frac{\partial A}{\partial \ell_n} - \frac{2Ac}{\ell_n}\right]. \end{aligned} \tag{S13}$$

Using the triangle-area identity

$$16A^2 = 4\ell_p^2 \ell_n^2 - (\ell_p^2 + \ell_n^2 - b^2)^2, \tag{S14}$$

the derivatives can be written explicitly as

$$\begin{aligned} D_p = \frac{K_C(c - c_0)}{16A\ell_p}\Big[ &- c_0 \ell_p^2(\ell_n^2 + b^2 - \ell_p^2) \\ &+ c\big((\ell_n^2 - b^2)^2 + (\ell_n^2 + b^2)\ell_p^2 - 2\ell_p^4\big)\Big], \end{aligned} \tag{S15}$$

$$\begin{aligned} D_n = \frac{K_C(c - c_0)}{16A\ell_n}\Big[ &- c_0 \ell_n^2(\ell_p^2 + b^2 - \ell_n^2) \\ &+ c\big((\ell_p^2 - b^2)^2 + (\ell_p^2 + b^2)\ell_n^2 - 2\ell_n^4\big)\Big]. \end{aligned} \tag{S16}$$

The Python implementation uses the prefactor $K_C^{\text{code}}$ in the local energy without a factor of 1/2. Therefore, $K_C = 2K_C^{\text{code}}$, and all reported coefficients follow the manuscript convention.

The analytical gradient and side-length formulations were compared using Mathematica. The side-length formulation was adopted in Python to reduce computational cost. The curvature-force calculations were additionally tested using two independent numerical implementations, yielding consistent results.

The expressions derived above describe the force contribution from a single local curvature penalty acting on its middle vertex. To obtain the total curvature force acting on each physical vertex, we differentiate all local curvature-energy contributions. For each incident cell, these include the curvature penalty centered at the vertex and the penalties centered at its two neighboring vertices along the cell boundary. The resulting contributions are summed over all cells sharing the physical vertex.

For degenerate triangles with zero area, the local curvature-force contribution is set to zero as a numerical convention. The analytical force expressions are evaluated only for nondegenerate triangles with nonzero side lengths.

#### III. SIMULATION PARAMETERS

The contractility and drag coefficient are set to $\Gamma = 1$ and $\mu = 0.5$, respectively. Vertex positions are updated using the explicit Euler method with integration time step $\Delta t = 0.001$. The initial tissue is constructed as a periodic Voronoi tessellation from a $20 \times 20$ hexagonal lattice of seed points, giving $N_c = 400$ cells. Each seed point receives an independent random displacement drawn uniformly from $[0, 0.2)$ in each coordinate. The simulation-box area is kept fixed, with periodic boundary conditions in both directions. Cell growth and division are not included.

For each parameter combination, we perform 10 independent simulations. Each simulation is run for $5.5 \times 10^5$ integration steps, with the first $0.5 \times 10^5$ steps excluded as an initial equilibration period. With $\Delta t = 0.001$, these correspond to 550 and 50 simulation time units, respectively. Simulation configurations were saved every 1000 integration steps, corresponding to one simulation time unit.

T1 transitions occur when an edge becomes shorter than $l_{\text{T1}} = 0.01$. The edge is replaced by a new edge perpendicular to the old one, with length $l_{\text{new}} = 1.1 l_{\text{T1}}$. The line-tension correlation time is $\tau = 0.1282$, equivalent to 128.2 integration steps. The simulation parameters are summarized in Table S1.

TABLE S1. Simulation parameters used in the vertex-model implementation. Lengths and times are expressed in simulation units unless stated otherwise.

| Parameter | Value | Description |
| --- | --- | --- |
| $N_c$ | 400 | Number of cells |
| Initial seed lattice | $20 \times 20$ hexagonal lattice | Seeds for the Voronoi tessellation |
| Boundary conditions | Periodic in both directions | Fixed simulation-box area |
| Independent simulations | 10 | Runs per parameter combination |
| Simulations for $(p_0, \sigma)$ space | 221 | One run per $(p_0, \sigma)$ |
| $\Delta t$ | 0.001 | Integration time step |
| Number of integration steps | $5.5 \times 10^5$ | Total simulation duration |
| Thermalization steps | $0.5 \times 10^5$ | Initial discarded steps |
| $\bar{\Gamma}$ | 1 | Dimensionless contractility |
| $\mu$ | 0.5 | Drag coefficient |
| $l_{\mathrm{T1}}$ | 0.01 | T1 transition threshold length |
| $l_{\mathrm{new}}$ | $1.1 l_{\mathrm{T1}}$ | New edge length after a T1 transition |
| $\tau$ | 0.1282 | Line-tension correlation time |
| $p_0$ | 3.5–4.0 | Preferred shape index |
| $\sigma$ | 0–0.2 | Line-tension noise amplitude |
| $K_C$ | 0, 0.125, 0.25, 0.5, 1.0 | Curvature rigidity coefficient |
| $c_0$ | 0.806, 1.612, 2.418 | Preferred curvature |
| Saving interval | 1000 | Integration steps between saved configurations |
| $A_0$ | 1 | Preferred cell area |
| $K$ | 1 | Area elasticity coefficient |

TABLE S2. Experimental epithelial datasets used for morphological comparisons. Symbols and colors correspond to the markers in the main figures. Cell coverage is the frame-averaged percentage of cells retained for morphological analysis.

| Dataset | Species and tissue | Frame interval | Frames used/total | Coverage (%) | Publication and data |
| --- | --- | --- | --- | --- | --- |
| ★ Wild-type wing | *D. melanogaster*, pupal wing | ~5 min | 234/234 | 71.28 | Herszterg et al. (2025); data |
| ★ Dumpy mutant wing | *D. melanogaster*, pupal wing | ~5 min | 186/186 | 47.58 | Herszterg et al. (2025); data |
| ■ EpiCure Movie 1 | Quail, gastrulating tissue | 6 min | 30/30 | 40.57 | Michaut et al. (2025); data |
| ■ EpiCure Movie 2 | *D. melanogaster*, pupal abdomen | 5 min | 30/30 | 65.72 | Phan et al. (2024); data |
| ■ EpiCure Movie 3 | *Danio rerio*, adult telencephalon | 60 h | 11/11 | 54.01 | Mancini et al. (2023); data |
| ■ EpiCure Movie 4 | *D. melanogaster*, pupal notum | ~5 min[a] | 172/178 | 93.82 | Cumming et al. (2026); data |
| ● Neural tube | *Mus musculus*, apical neuroepithelium | E11.5 | 13/13 | 100.0 | Bocanegra-Moreno et al. (2023) |

Frames are reported as analyzed/available for time-lapse datasets. [a]The acquisition interval for EpiCure Movie 4 is was unavailable; 5 min is estimated frame interval. Neural tube data comprise 13 images from a single developmental time point. Coverage is the frame-averaged percentage of cells retained for morphological analysis..

### IV. MORPHOLOGICAL ANALYSIS OF EXPERIMENTAL EPITHELIAL TISSUES

#### A. Experimental epithelial datasets

The experimental wing and EpiCure datasets were obtained from publicly available repositories: the *Drosophila* wing dataset [1] (DOI) and the EpiCure collection [2] (DOI).

The *Drosophila* pupal wing dataset contains wild-type (★) and Dumpy mutant (★) recordings associated with the study of Herszterg et al. [3]. The EpiCure collection provides curated cell segmentation and tracking data from different epithelial systems [4]. We included four movies from the EpiCure collection: three from the Figure 5 dataset, including quail gastrulating tissue (■) [5], *Drosophila* pupal abdominal epithelium (■) [6], and adult zebrafish telencephalon (■) [7], together with a separate *Drosophila* pupal notum movie (■) [8]. Image 4 of the EpiCure Figure 5 dataset was excluded because it contained only a single frame. In addition, we included the apical neuroepithelium of the developing mouse neural tube at E11.5 (●), for which cell polygon coordinates were already available [9].

The experimental datasets are summarized in Table S2.

To enable consistent geometric comparisons between experimental epithelial tissues and vertex-model simulations, we developed a computational framework for reconstructing polygonal cell meshes from previously segmented images. The same polygon reconstruction and morphological analysis methods were applied to the *Drosophila* pupal wing and EpiCure datasets, with dataset-specific file reading, preprocessing, and cell-selection procedures. The scripts for both datasets are publicly available and can be used with the downloaded data to reconstruct cell polygons, extract vertex coordinates, calculate morphological measurements (effective shape index, cell anisotropy, and fraction of sharp cells), and generate tissue snapshots colored by anisotropy and four-panel figures for visual comparison with the original segmentation images.

For the *Drosophila* wing datasets, individual cell identities were obtained from RGB-labelled segmentation images (`cell_identity.tif`), with each cell represented by a distinct color. These images were converted into integer-labelled cell regions, and narrow boundary seams were assigned to neighboring cells when appropriate. The EpiCure datasets provided integer-labelled segmentation images (`*_labels.tif`), which were used directly after relabelling and correction of narrow segmentation seams where necessary.

#### B. Polygon reconstruction and post-processing algorithm

The polygon reconstruction and post-processing workflow consisted of the following steps:

1. **Interface reconstruction.** A global network of cell–cell interfaces was constructed by identifying boundaries between neighboring cell labels. Each interface was reconstructed only once and shared by its two adjacent cells. Junctions were identified from this network, and cell boundaries were represented by straight edges, consistent with the vertex-model assumptions.

2. **Resolution of ambiguous junctions.** Where more than three edges met at a single junction (vertex), the configuration was resolved by introducing a short edge connecting two inferred tricellular junctions. This was done to obtain a mesh with tricellular junctions, consistent with the vertex-model geometry. The highest percentage of corrections was observed in the Dumpy mutant wing dataset (0.34%, pooled over all analyzed frames).

3. **Cell selection and boundary exclusion.** Cells touching external tissue boundaries, adjacent to internal segmentation holes, or containing unresolved geometric features were excluded. For the *Drosophila* wing datasets, the outer five cell-neighbor layers were additionally excluded from morphological measurements, with the fifth excluded layer retained as a guard layer during reconstruction.

4. **Polygon validation.** The reconstructed polygons were checked for invalid geometries, overlapping edges, and unresolved topology. Frames that could not be reconstructed successfully were excluded from the analysis.

The numbers of successfully analyzed frames and fractions of retained cells are summarized in Table S2.

#### C. Quality control and data averaging

To assess reconstruction quality, all successfully analyzed frames were manually checked by comparing the reconstructed polygons with the corresponding segmented images. Representative examples are shown in Fig. S10a,b.

For comparison with the simulations, the wing measurements were averaged over consecutive groups of 30 frames, including the final incomplete group, while the EpiCure measurements were averaged over all successfully analyzed frames of each movie, with temporal variability quantified by the standard deviation. These averaged results are presented in Fig. **??**e. For the mouse neural tube, measurements from different spatial regions were treated separately without temporal averaging.

### SUPPLEMENTAL FIGURES

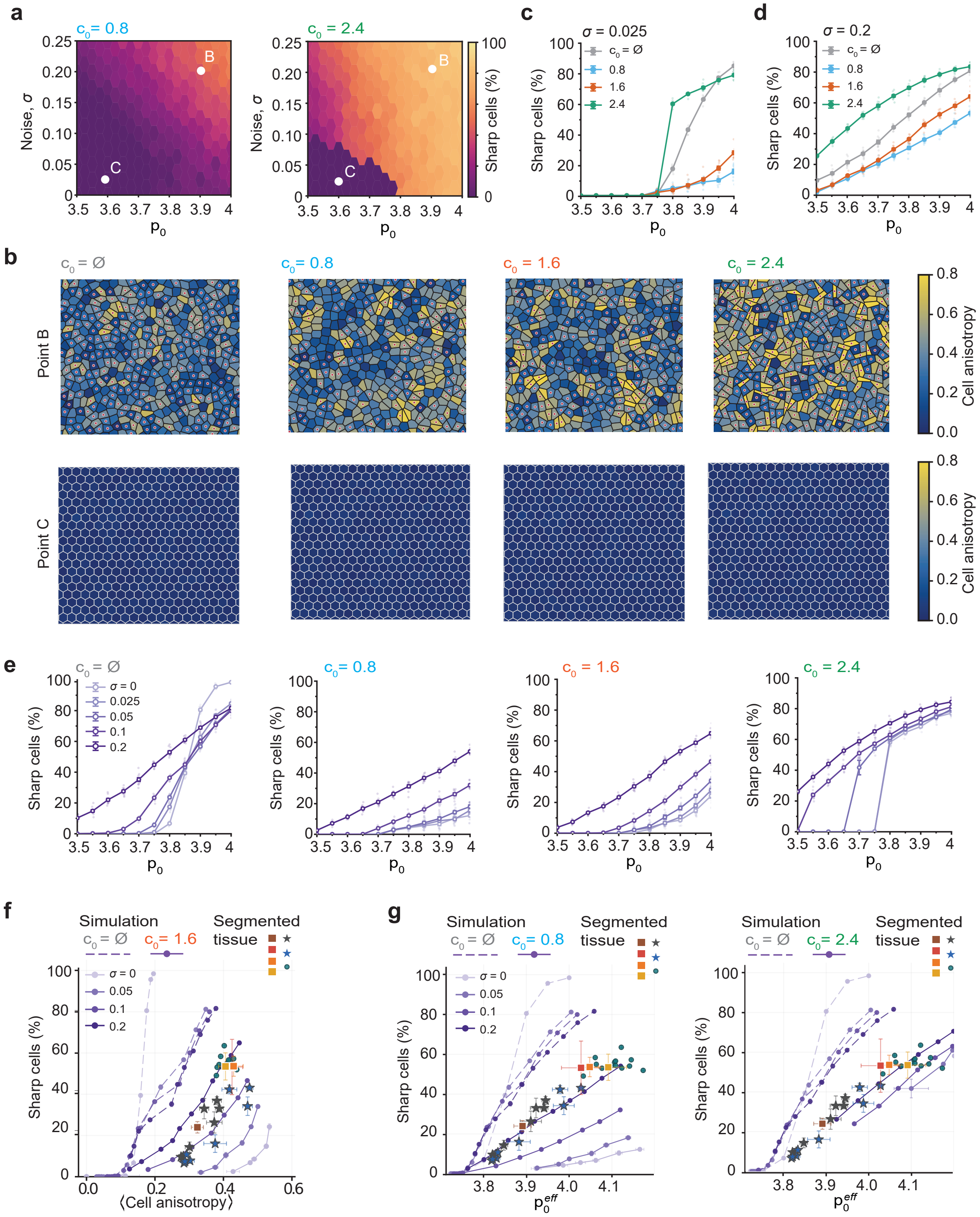


FIG. S1. **Preferred curvature and noise regulate tissue morphology.** **a**, Fraction of sharp cells in the $(p_0, \sigma)$ phase diagram for $c_0 = c_0^{\mathrm{HEX}}/2 \approx 0.8$ (left) and $c_0 = 3c_0^{\mathrm{HEX}}/2 \approx 2.4$ (right). **b**, tissue snapshots without curvature regulation ($c_0 = \varnothing$) and with preferred curvatures $c_0 = 0.8$, 1.6, and 2.4 at point B ($p_0 = 3.9$, $\sigma = 0.2$; top) and point C ($p_0 = 3.6$, $\sigma = 0.025$; bottom) on panel a. Cells are colored by anisotropy, with sharp cells marked by red dots. **c,d**, Fraction of sharp cells versus $p_0$ for $c_0 = \varnothing$ and different preferred curvatures at low ($\sigma = 0.025$, **c**) and high ($\sigma = 0.2$, **d**) noise. **e**, Fraction of sharp cells versus $p_0$ at different noise levels ($\sigma = 0$, 0.025, 0.05, 0.1, and 0.2), shown separately for $c_0 = \varnothing$ and three preferred curvatures. **f**, Fraction of sharp cells versus mean cell anisotropy for $c_0 = \varnothing$ (dashed lines) and with $c_0 = c_0^{\mathrm{HEX}}$ (solid lines) at different noise levels, compared with experimentally segmented tissues. **g**, Fraction of sharp cells versus effective shape index $p_0^{\mathrm{eff}}$ for $c_0 = \varnothing$ (dashed lines) and with $c_0 = c_0^{\mathrm{HEX}}/2$ (left) and $c_0 = 3c_0^{\mathrm{HEX}}/2$ (right; solid lines), compared with experimentally segmented tissues. Experimental datasets and corresponding symbols in **f,g** are as in Fig. 1. All simulation measurements were obtained at the end of simulations for $N_c = 400$ cells. In **c–e**, curves show mean ± SEM from 10 independent simulations per condition.

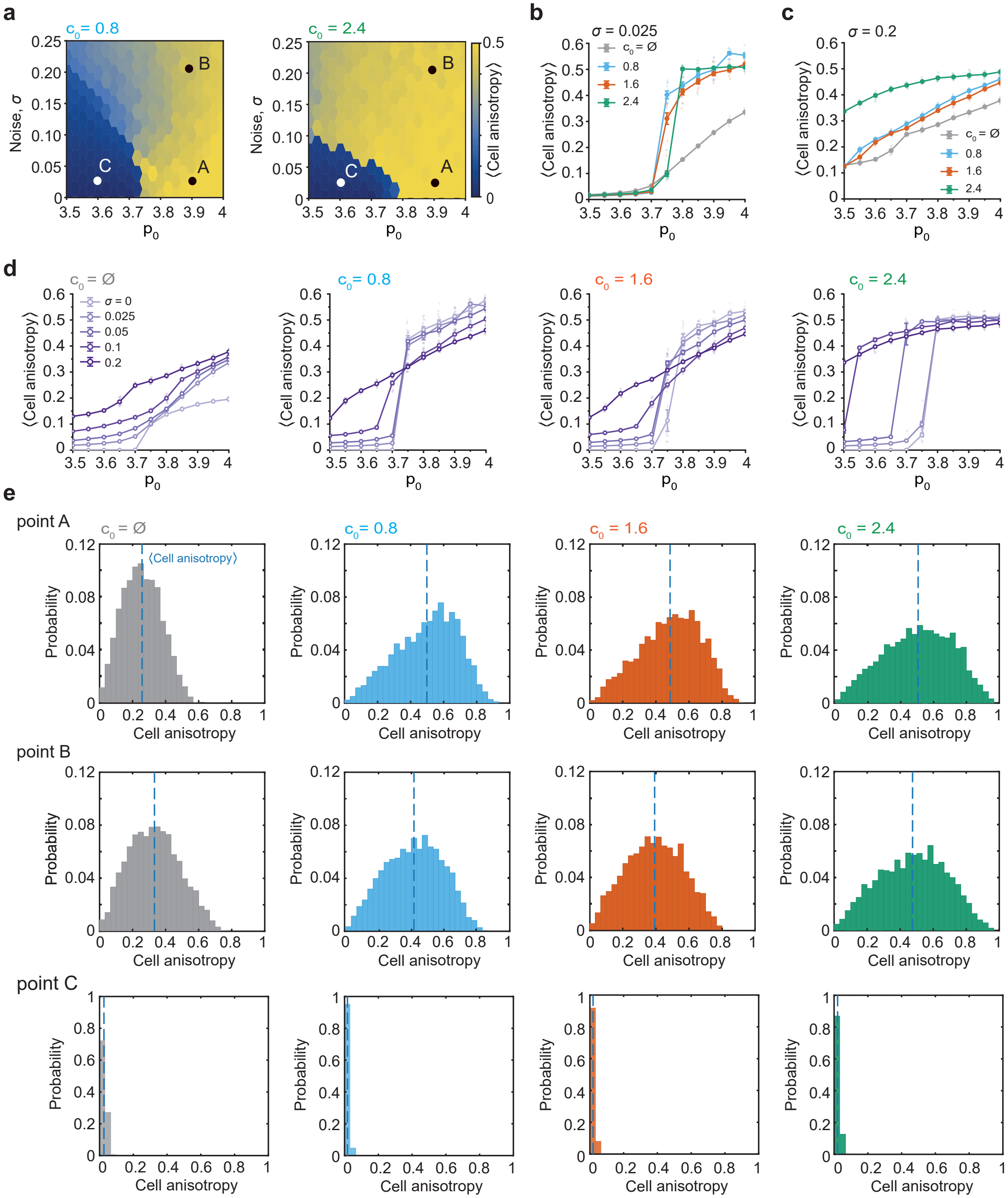


FIG. S2. **Preferred curvature and noise regulate cell anisotropy in epithelial tissues.** **a**, Mean cell anisotropy in the $(p_0, \sigma)$ phase diagram for the vertex model with $c_0 = c_0^{\mathrm{HEX}}/2 \approx 0.8$ (left) and $c_0 = 3c_0^{\mathrm{HEX}}/2 \approx 2.4$ (right). Points A, B and C indicate selected simulation conditions. **b,c**, Mean cell anisotropy versus preferred normalized perimeter $p_0$ for vertex model without curvature regulation ($c_0 = \varnothing$) and with different preferred curvatures at low ($\sigma = 0.025$, **b**) and high ($\sigma = 0.2$, **c**) noise. **d**, Mean cell anisotropy versus $p_0$ at different noise levels ($\sigma = 0$, 0.025, 0.05, 0.1, and 0.2), shown separately for the vertex model ($c_0 = \varnothing$) and curvature regulated model with three different preferred curvatures. **e**, Distributions of cell anisotropy for $c_0 = \varnothing$ and with different preferred curvatures at point A ($p_0 = 3.9$, $\sigma = 0.025$), point B ($p_0 = 3.9$, $\sigma = 0.2$), and point C ($p_0 = 3.6$, $\sigma = 0.025$). Dashed lines indicate mean cell anisotropy. Cell anisotropy distributions were obtained by pooling cells from 10 independent simulations per condition. Measurements were obtained at the end of simulations for $N_c = 400$ cells. In **b–d**, curves show mean $\pm$ SEM from 10 independent simulations per condition.

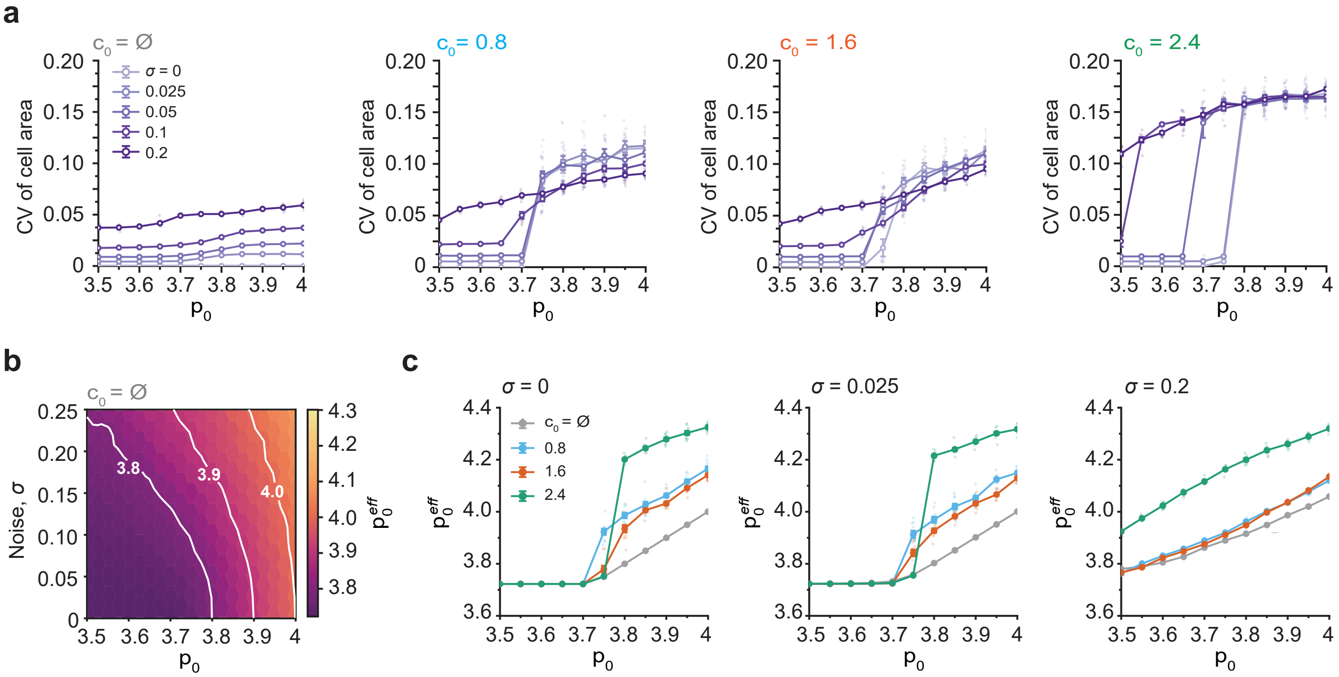


FIG. S3. **Preferred curvature and noise regulate cell area variation and effective shape index in epithelial tissues.** **a**, Coefficient of variation (CV) of cell area versus preferred normalized perimeter $p_0$ at different noise levels ($\sigma = 0$, 0.025, 0.05, 0.1, and 0.2), shown separately for vertex model without curvature regulation $c_0 = \varnothing$ and with $c_0 = c_0^{\mathrm{HEX}}/2 \approx 0.8$, $c_0^{\mathrm{HEX}} \approx 1.6$, and $3c_0^{\mathrm{HEX}}/2 \approx 2.4$. **b**, Phase diagram of the measured effective shape index $p_0^{\mathrm{eff}}$ in the $(p_0, \sigma)$ phase diagram for vertex model without curvature regulation $c_0 = \varnothing$. **c**, Effective shape index $p_0^{\mathrm{eff}}$ versus preferred normalized perimeter $p_0$ for $c_0 = \varnothing$ and with different preferred curvatures at at $\sigma = 0$ (left), 0.025 (middle), and 0.2 (right). Measurements were obtained at the end of simulations for $N_c = 400$ cells. In **a,c**, curves show mean $\pm$ SEM from 10 independent simulations per condition.

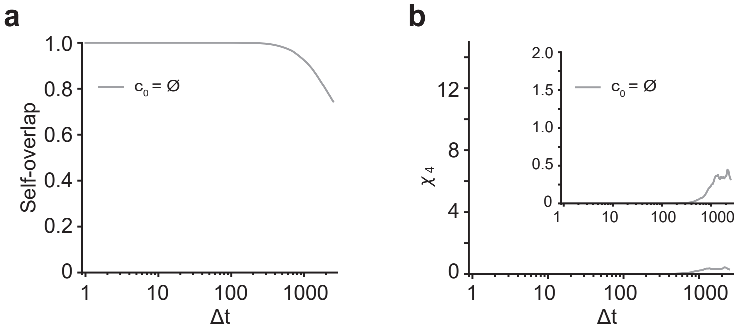


FIG. S4. **Long-time dynamics in the glassy region of the vertex model.** **a**, Self-overlap function $F_s(\Delta t)$ for the vertex model without curvature regulation ($K_C = 0$, $c_0 = \varnothing$) at point A ($p_0 = 3.9$, $\sigma = 0.025$), obtained from an extended simulation to investigate cell mobility over longer timescales. **b**, Corresponding four-point susceptibility $\chi_4(\Delta t)$, with the inset showing the same data on an expanded vertical scale. Both measurements were obtained from a single extended simulation of $5.05 \times 10^6$ integration steps, with the first $5 \times 10^4$ steps discarded as equilibration.

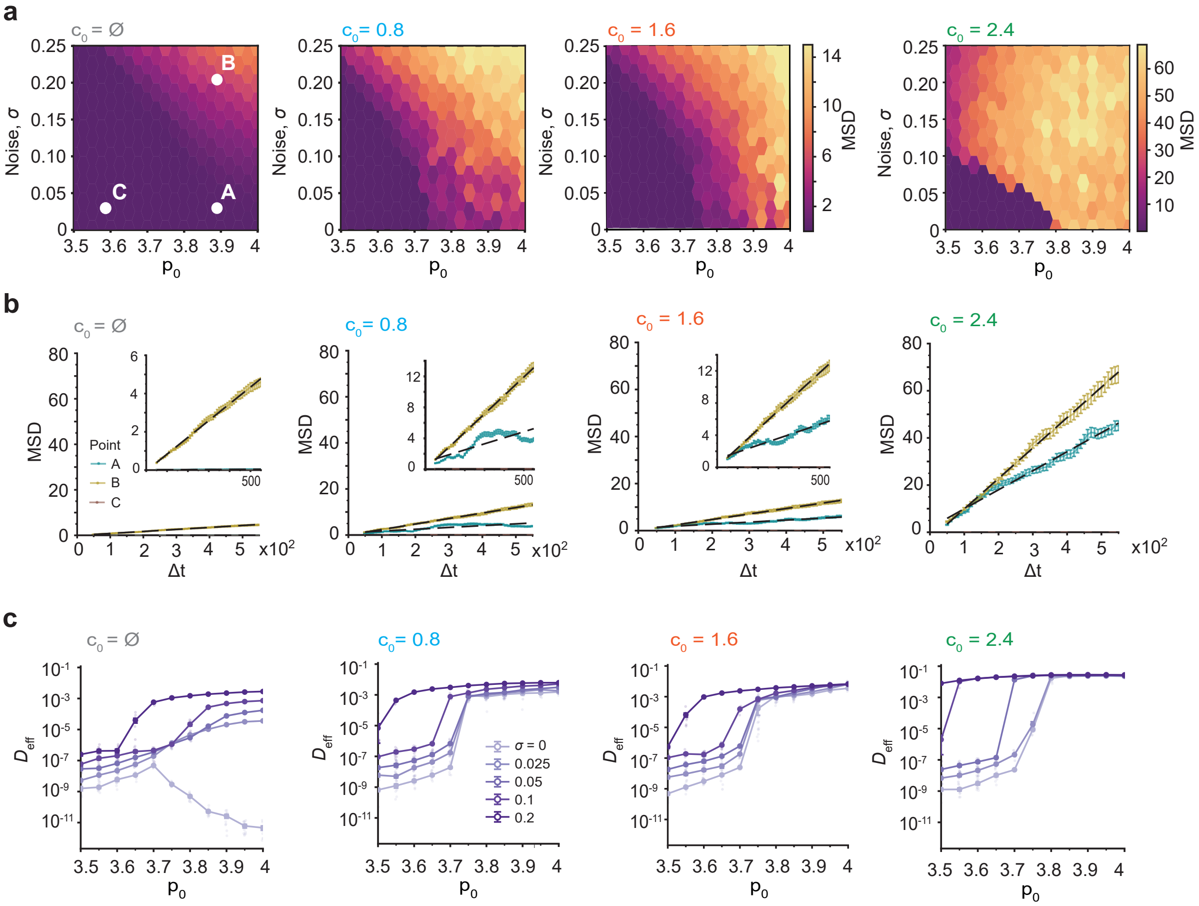


FIG. S5. **Impact of preferred curvature and noise on cell displacement and effective diffusion in epithelial tissues.** **a**, Phase diagrams of drift-corrected mean-squared displacement (MSD) in the $(p_0, \sigma)$ plane without curvature regulation ($c_0 = \varnothing$) and with preferred curvatures $c_0 = c_0^{\mathrm{HEX}}/2 \approx 0.8$, $c_0^{\mathrm{HEX}} \approx 1.6$, and $3c_0^{\mathrm{HEX}}/2 \approx 2.4$. Points A, B and C indicate selected simulation conditions. **b**, MSD as a function of time for representative single simulations at point A ($p_0 = 3.9$, $\sigma = 0.025$), point B ($p_0 = 3.9$, $\sigma = 0.2$), and point C ($p_0 = 3.6$, $\sigma = 0.025$), shown separately for $c_0 = \varnothing$ and with different preferred curvatures. Black lines indicate linear fits used to estimate the effective diffusion coefficient $D_{\mathrm{eff}}$. **c**, Effective diffusion coefficient $D_{\mathrm{eff}}$ versus preferred normalized perimeter $p_0$ at different noise levels for $c_0 = \varnothing$ and with three preferred curvatures. Curves represent the mean over 10 independent simulations per condition. All dynamical analyses were performed after thermalization , using configurations recorded between integration steps $5 \times 10^4$ and $5.5 \times 10^5$.

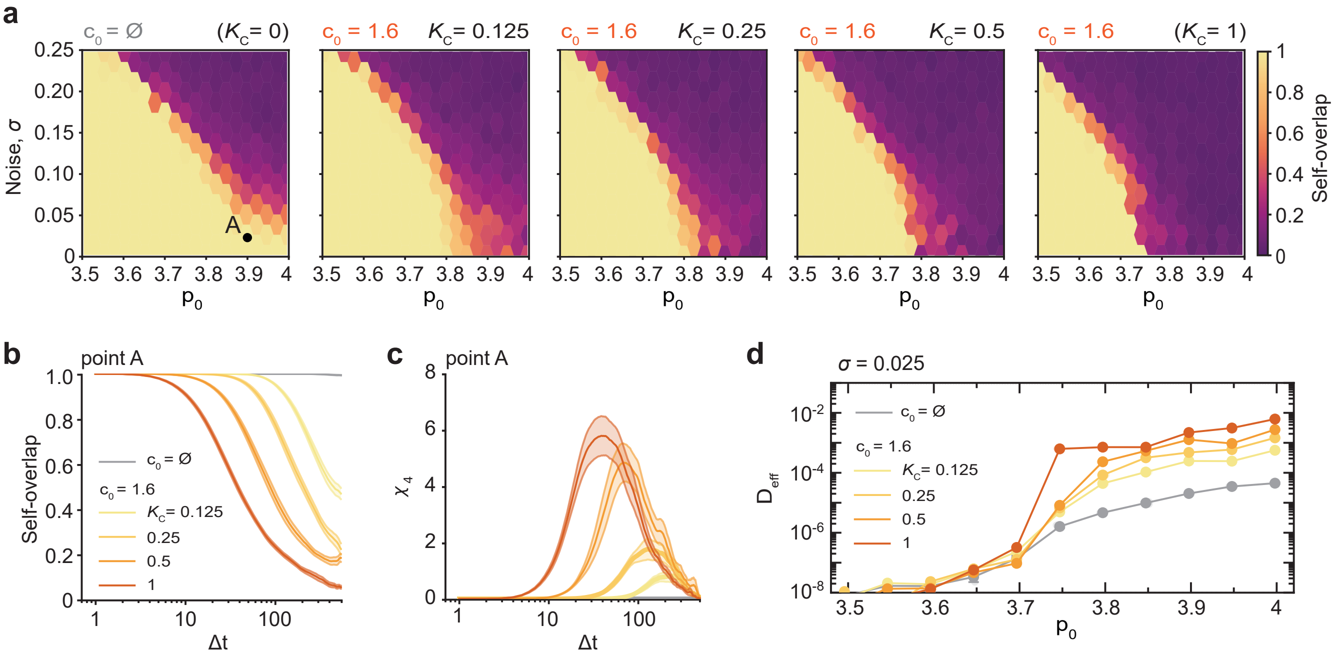


FIG. S6. **Impact of curvature stiffness on tissue dynamics.** **a**, Reference-based self-overlap $F_s(500)$ in the $(p_0, \sigma)$ phase diagram for the vertex model without curvature regulation ($K_C = 0$, $c_0 = \varnothing$, left) and with preferred curvature $c_0 = c_0^{\mathrm{HEX}} \approx 1.6$ and increasing curvature stiffness $K_C = 0.125$, 0.25, 0.5, and 1. **b**, Time-origin-averaged self-overlap function $\Theta(\Delta t)$ at point A ($p_0 = 3.9$, $\sigma = 0.025$) for $c_0 = \varnothing$ and different curvature stiffness values. **c**, Four-point susceptibility $\chi_4(\Delta t)$ at point A for the same conditions as in **b**. **d**, Effective diffusion coefficient $D_{\mathrm{eff}}$ (in units of $A_0$ per simulation time unit) versus preferred normalized perimeter $p_0$ at low noise ($\sigma = 0.025$) for $c_0 = \varnothing$ and different curvature stiffness values. In all panels with curvature regulation, the preferred curvature was fixed at $c_0 = c_0^{\mathrm{HEX}} \approx 1.6$, corresponding to the natural curvature of a regular hexagon. All dynamical analyses were performed after thermalization, using configurations recorded between integration steps $5 \times 10^4$ and $5.5 \times 10^5$. In **b,c**, $\Delta t$ denotes the lag time in simulation time units, and curves and shaded bands represent the mean and standard error of the mean over 10 independent simulations, respectively. In **d**, results represent the mean over 10 independent simulations per condition.

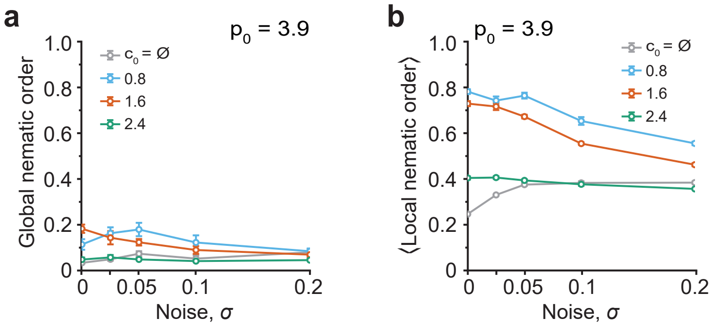


FIG. S7. **Increasing noise reduces global and local nematic ordering in epithelial tissues.** **a**, Global nematic order parameter $S$ as a function of noise in the internal line tension $\sigma$ for vertex model without curvature regulation ($c_0 = \varnothing$) and with preferred curvatures $c_0 = c_0^{\mathrm{HEX}}/2 \approx 0.8$, $c_0^{\mathrm{HEX}} \approx 1.6$, and $3c_0^{\mathrm{HEX}}/2 \approx 2.4$. **b**, Mean local nematic order parameter $S_{\mathrm{loc}}$ as a function of $\sigma$ for the same conditions as in **a**. All simulations were performed at $p_0 = 3.9$, with measurements obtained at the end of simulation for $N_c = 400$ cells. Curves show mean ± SEM from 10 independent simulations per condition.

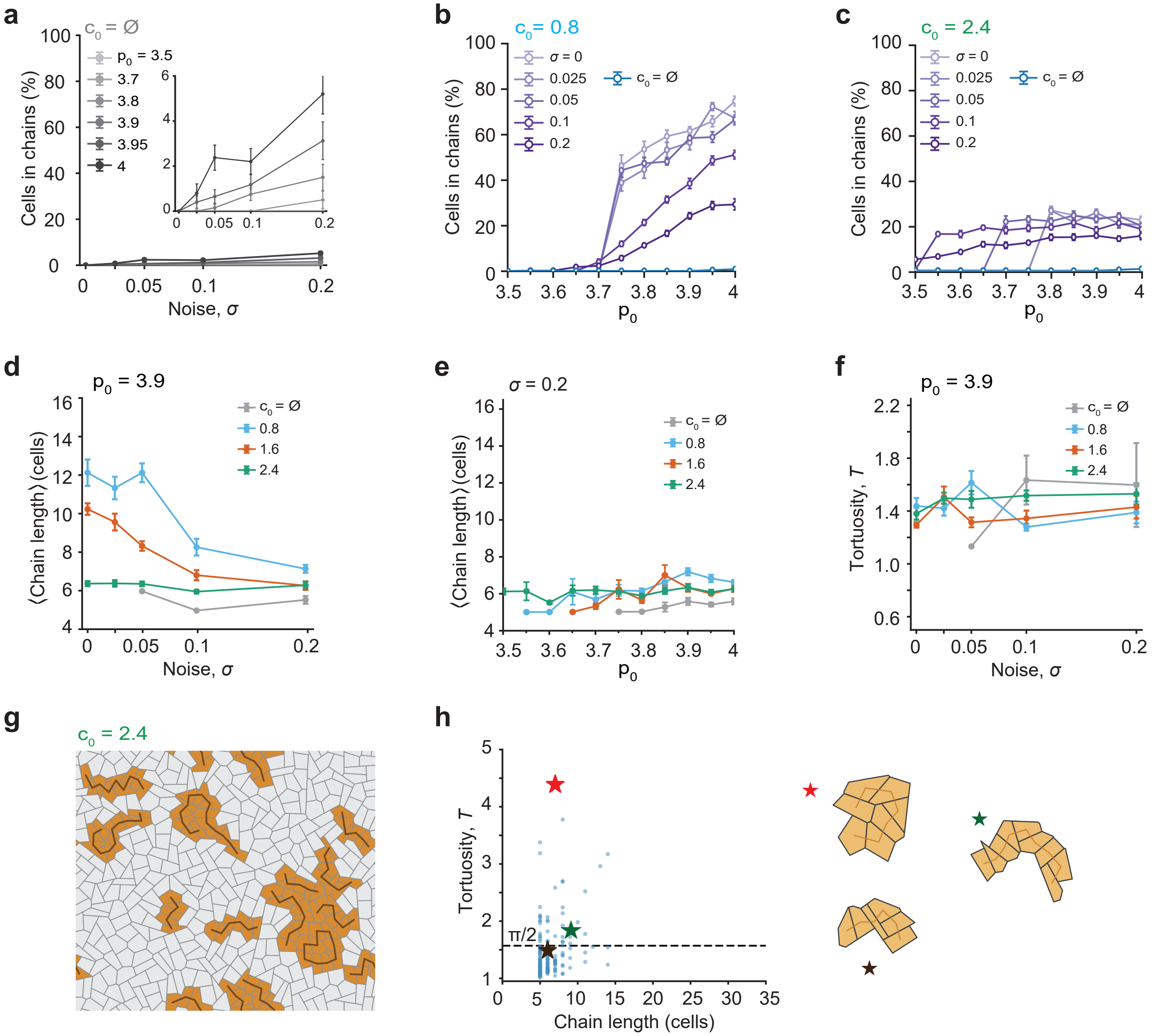


FIG. S8. **Preferred curvature and noise regulate the formation, length, and tortuosity of cell chains in epithelial tissues.** **a**, Percentage of cells belonging to chains versus noise $\sigma$ for vertex model without curvature regulation ($c_0 = \varnothing$) at different preferred normalized perimeters $p_0$. The inset shows an expanded vertical scale. **b,c**, Percentage of cells belonging to chains versus $p_0$ at different noise levels for $c_0 = c_0^{\mathrm{HEX}}/2 \approx 0.8$ (**b**) and $c_0 = 3c_0^{\mathrm{HEX}}/2 \approx 2.4$ (**c**), compared with $c_0 = \varnothing$ with low noise $\sigma = 0.025$. **d**, Mean chain length versus noise $\sigma$ at $p_0 = 3.9$ for $c_0 = \varnothing$ and different preferred curvatures. **e**, Mean chain length, expressed as the number of cells per chain, versus $p_0$ at high noise ($\sigma = 0.2$) for $c_0 = \varnothing$ and different preferred curvatures. **f**, Mean tortuosity $T$ versus noise $\sigma$ at $p_0 = 3.9$ for $c_0 = \varnothing$ and different preferred curvatures. **g**, Representative tissue snapshot for vertex model with $c_0 = 3c_0^{\mathrm{HEX}}/2$ at $p_0 = 3.9$ and $\sigma = 0.025$, with cells belonging to chains highlighted in orange. **h**, Chain tortuosity versus chain length for the same conditions as in **g**. Each point represents an individual chain pooled from 10 independent simulations. The dashed line indicates $T = \pi/2$, and colored stars identify representative chains illustrated alongside the plot. Measurements were obtained at the end of simulations for $N_c = 400$ cells. In **a–f**, curves show mean ± SEM from 10 independent simulations per condition.

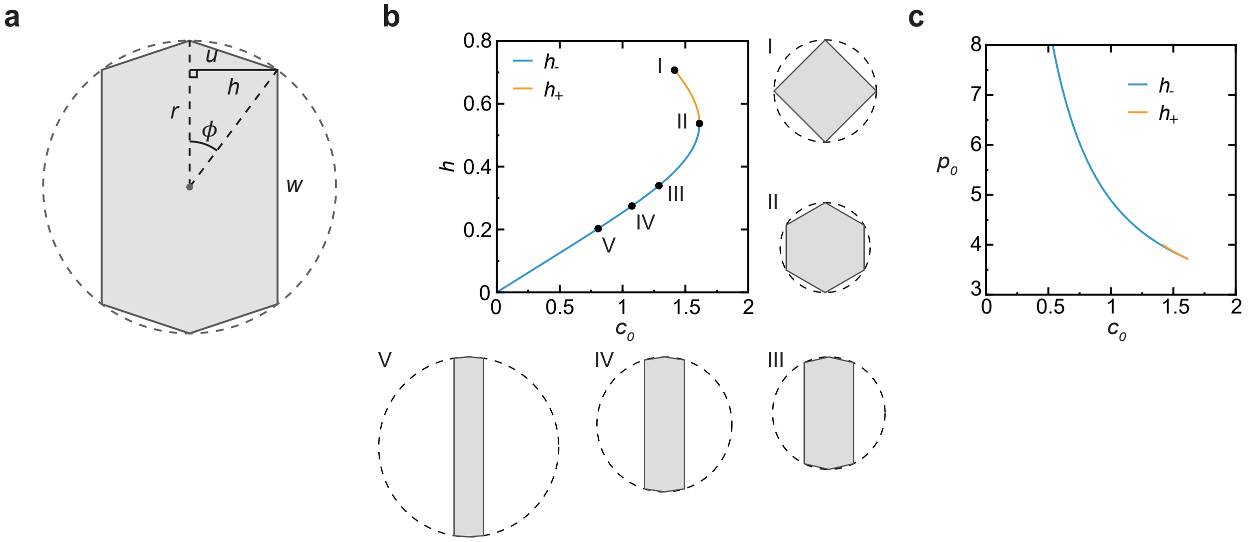


FIG. S9. **Minimization of energy for single cell.** **a**, Schematic representation of a hexagonal shape with two symmetry axes inscribed in a circle of radius $r$. The hexagon has four sides of length $u$ and two opposite sides of length $w$. $h$ indicates the height of triangle opposing angle $\phi$. **b**, The dependence of $h$ for varying curvature $c_0 = 1/r$, for hexagonal shapes with unit area $a = 1$ that minimize all energy terms in eq. (S1). The corresponding shapes at specific points are indicated. The $h_{\pm}$ corresponds to different branches of solutions of the minimization problem. **c**, The $p_0$ corresponding to hexagonal shapes that minimize all energy terms in eq. (S1) for varying curvature.

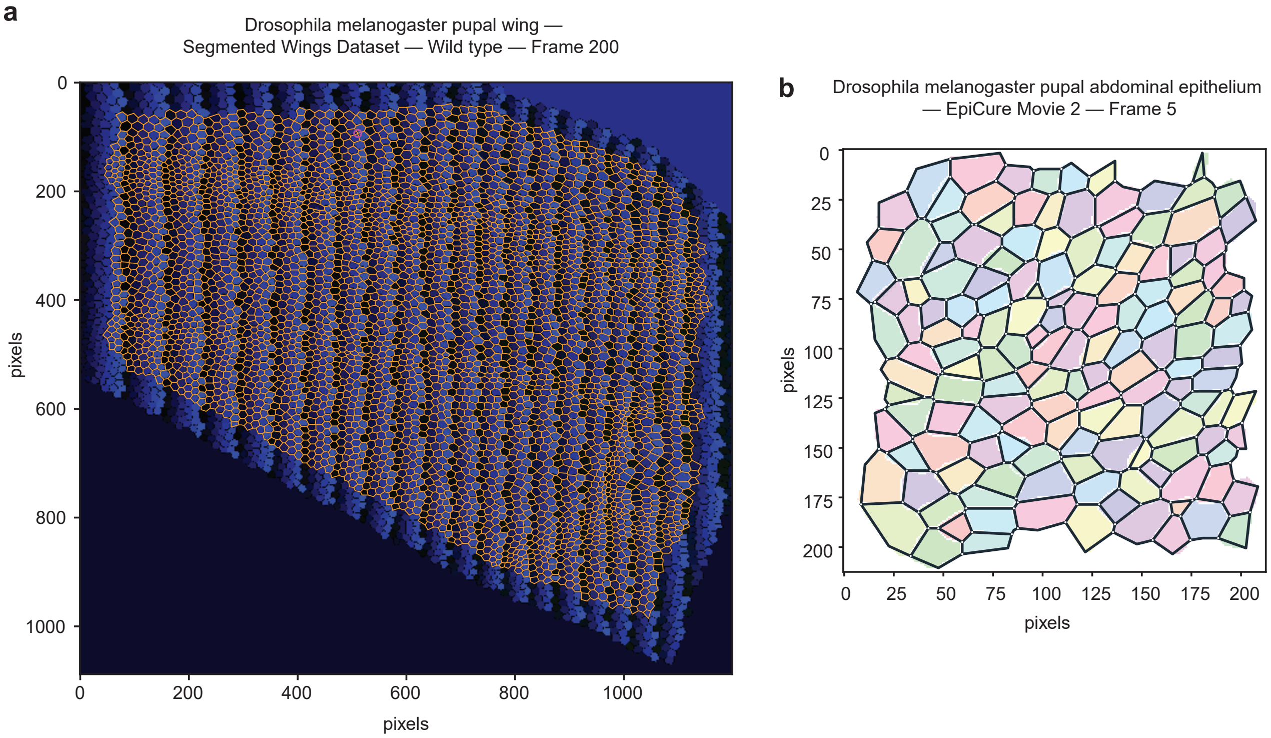


FIG. S10. **Validation of polygon reconstruction against experimental epithelial segmentations.** **a**, Representative *Drosophila melanogaster* pupal wing (wild type, frame 200), showing the overlay of reconstructed polygonal meshes (orange) on the original segmented TIFF image (blue). **b**, Representative *Drosophila melanogaster* pupal abdominal epithelium from the EpiCure dataset (Movie 2, frame 5), showing reconstructed straight-edge polygons overlaid on the original segmented cells (pastel colors). In both datasets, the reconstructed polygon boundaries show good spatial agreement with the original segmentation.

#### SUPPLEMENTARY VIDEOS

**Video S1. Cell anisotropy.** Video of simulated tissue at point A ($p_0 = 3.9$, $\sigma = 0.025$) without curvature regulation ($K_c = 0$), leftmost column and with preferred curvatures $c_0 = c_0^{\mathrm{HEX}}/2$, $c_0^{\mathrm{HEX}}$, $3c_0^{\mathrm{HEX}}/2$ in the subsequent columns. Cells are colored by anisotropy, and sharp cells are marked with red dots. The video includes both the thermalization period of $0.5 \times 10^5$ integration steps (50 simulation time units) and the following $5 \times 10^5$ integration steps (500 simulation time units) that were considered for estimating relevant quantities in main and SM Figures. Frames are recorded every one simulation time unit.

**Video S2. Cell trajectories.** Video of simulated tissue at point A ($p_0 = 3.9$, $\sigma = 0.025$) without curvature regulation ( $K_C = 0$) ,left-most and with with preferred curvatures $c_0 = c_0^{\mathrm{HEX}}/2$, $c_0^{\mathrm{HEX}}$, $3c_0^{\mathrm{HEX}}/2$ in the subsequent columns. Trajectories of four cells (blue, orange, green and red) were tracked for 500 simulation time units, after discrading initial thermalizaiton period of 50 simulation time units. The video duration is the same as in Video S1. Frames are recorded every one simulation time unit.

**Video S3. Local nematic order.** Video of simulated tissue at point A ($p_0 = 3.9$, $\sigma = 0.025$) without curvature regulation ($K_c = 0$), leftmost column and with preferred curvatures $c_0 = c_0^{\mathrm{HEX}}/2$, $c_0^{\mathrm{HEX}}$, $3c_0^{\mathrm{HEX}}/2$ in the subsequent columns. Cells are colored by local nematic order. Duration of the video as in Video S1. Frames are recorded every one simulation time unit.

**Video S4. Chain-like structures in the tissue.** Video of simulated tissue at point A ($p_0 = 3.9$, $\sigma = 0.025$) without curvature regulation ($K_c = 0$), leftmost column and with preferred curvatures $c_0 = c_0^{\mathrm{HEX}}/2$, $c_0^{\mathrm{HEX}}$, $3c_0^{\mathrm{HEX}}/2$ in the subsequent columns. Chains are defined as groups of at least five elongated cells (cell anisotropy $s \geq 0.385$) connected through shared interfaces that are among the two longest edges of both adjacent cells. Duration of the video as in Video S1. Frames are recorded every one simulation time unit.

---


[1] S. Cicolini, Data segmented wings, Zenodo dataset (2024), wild-type and Dumpy-mutant Drosophila pupal wing recordings.

[2] G. Letort, A. Michaut, L. Valon, N. Dray, T. Cumming, L. Xénard, M.-S. Phan, J. Gros, F. Schweisguth, J.-Y. Tinevez, L. Bally-Cuif, and R. Levayer, Epithelium movies with curated segmentation and tracks – dataset for EpiCure, Zenodo dataset (2026), curated epithelial movies and segmentation labels.
